# A surface-conditioned drifting model for predicting ordered water in protein structures

**DOI:** 10.64898/2026.12.09.772535

**Authors:** Zhaoqi Shi, Xiandi Jiang, Xin Zheng, Yichen Li, Rui Shi, Zaixing Yang

## Abstract

Ordered water molecules are part of protein structure and of every binding interface, yet they are resolved only in high-resolution crystal structures and are absent from predicted models. Here we present MasifWater, a generative model that predicts ordered water from the molecular surface of a protein and an element-level description of the atoms beneath it, without sequence information. Candidate water positions are generated in a single step by a network trained with a drifting objective, which attracts generated points to crystallographic waters and repels them from one another; a ranker and two site-level models then select, refine and order the predicted sites. When every method is given the same asymmetric unit, MasifWater places ordered water more accurately than existing learned predictors, both on structures outside their training data and on structures released after it, and its advantage holds across levels of sequence identity to the training data. Its confidence recovers the physical determinants of ordered hydration, confinement by the concavity of the surface and anchoring by hydrogen-bond partners, on the energy scale of the crystallographic waters themselves. At protein–protein interfaces, MasifWater identifies the water that is already in place before the partner binds and places most of the bridging waters once the complex is formed. MasifWater thus provides a physically interpretable map of protein hydration for structural analysis and molecular design.

## 1 Introduction

Water molecules that are ordered enough to be seen in a crystal structure belong to the structure. They bridge hydrogen bonds between a protein and its ligand or partner protein, fill cavities and complete the coordination of metal ions, and a ligand group that displaces one of them pays a price in enthalpy and gains in entropy that can decide whether a modification improves binding[1–4]. Structure-based design therefore needs to know where the ordered waters of a site are, and which of them should be treated as part of the receptor[5–8].

Experiment answers this only at high resolution. The number of modelled waters falls steeply as resolution degrades, from more than one per residue at 1 Å to a few per hundred residues at 3 Å[9]; some deposited waters are poorly supported by the electron density[10]; and the structure predictors that now supply many starting models, such as AlphaFold 3 and Boltz-2, do not output solvent[11, 12]. Methods founded on physics obtain solvent densities and thermodynamic quantities from integral-equation theory, molecular dynamics or Monte Carlo sampling[13–17]; they describe the energetics of hydration sites but take minutes to hours per target and inherit the limits of the force field. Methods that learn from crystallographic waters are faster. Convolutional networks on voxel grids[18, 19] were followed by equivariant graph networks that place probes on polar atoms[20] and by generative models: SuperWater adapts the diffusion and confidence models of DiffDock[21] to water oxygens on an all-atom graph with protein language-model embeddings[22, 23], and WaterFlow uses flow matching with a confidence model[24, 25].

These generators transport noise to water positions along trajectories that are integrated over many steps, and their training objectives treat each sample as a draw from a density of water, without regard to the other samples. Neither feature fits the problem particularly well. The target is not a continuous density but a set of discrete sites, each to be occupied once, so independently drawn samples pile up on the easy sites and must be thinned afterwards; and when candidates can be seeded densely around the solute from its geometry alone, the generator’s real task is local, to move each seed onto the nearest site, not to carry it across the volume. Drifting models[26] offer a different training principle. A one-step generator is trained to follow a field computed from the data and from its own samples, which attracts each sample towards the data and repels it from the other samples; at equilibrium the field vanishes and the generated set matches the data. Applied to hydration, the attraction places candidates on water sites and the repulsion spreads them over all sites instead of concentrating them on a few.

A hydration site is a property of the solvent-exposed face of a molecule. It is defined by the local shape of the surface and by the hydrogen-bond donors and acceptors exposed on it, and it is largely indifferent to the fold underneath. This is the premise of molecular surface interaction fingerprinting (MaSIF), in which the solvent-excluded surface is described by geometric and chemical features on geodesic patches[27, 28], a representation that has since been used to design protein binders[29] and extended to surfaces that include a bound small molecule[30]. A surface describes where water can go; the atoms beneath it fix where exactly it sits.

Here we describe MasifWater, a model of ordered water that is conditioned on the molecular surface, including internal cavities, together with a residue-free description of the heavy atoms of the protein and of any bound ligand (Fig. 1). It uses neither the sequence nor a language model. A one-step drifting generator proposes candidates, a ranker scores them, and two models that act on the decoded sites correct their positions and their order. We compare MasifWater with WaterFlow, SuperWater, GalaxyWater-CNN and HydraProt on structures outside the training data of every method and on structures released after all training data, scored identically. We show that its advantage holds at every level of sequence identity to the training data and identify the waters that it adds; that its confidence recovers the two physical determinants of ordered hydration, confinement by the surface and anchoring by hydrogen bonds, on the energy scale of the crystallographic waters themselves; and, with independently solved unbound structures, how much of the water of a protein–protein interface is already in place, and predictable, before the partner arrives.

**Figure 1:**
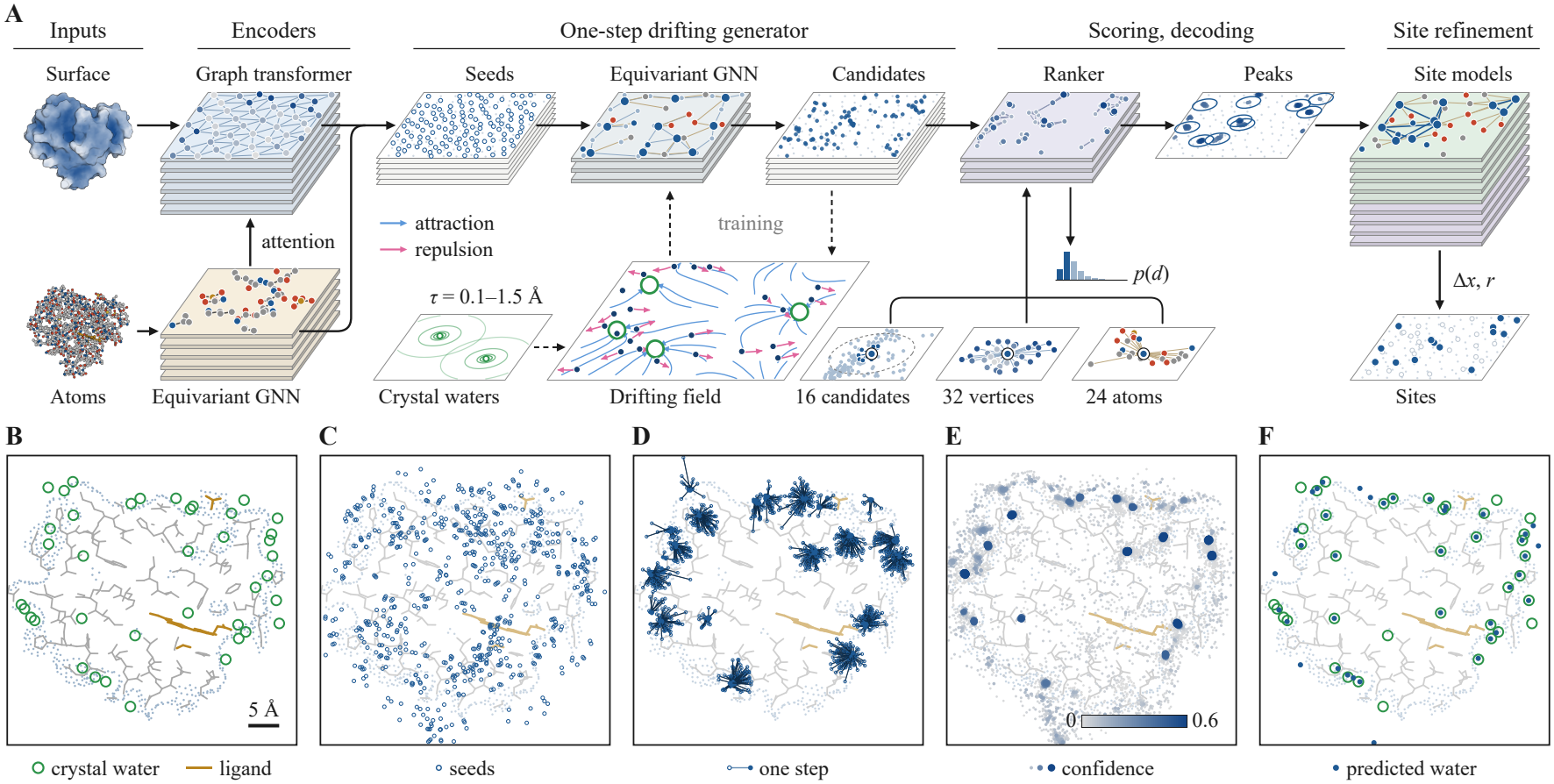
MasifWater. **A**, Architecture. The surface (all components, six MaSIF features per vertex) and the heavy atoms (element-level features, no residue identity) are encoded separately and fused at the vertices. Seeds placed from the geometry of the solute are moved in one step by an equivariant network; during training, the drifting field (lower rail) attracts the generated points to the crystallographic waters and repels them from one another at five length scales *τ*. A ranker predicts each candidate’s distance distribution *p* (*d*) to the nearest water from its 16 nearest candidates, 32 surface vertices and 24 atoms; peaks of the confidence become sites, which an offset model moves by Δ*x* and a rank model re-orders (*r*). **B**–**F**, The stages on myoglobin (PDB 1A6K; a slab through the haem plane): crystal structure and waters (B), seeds (C), the single step from the noised seeds to the candidates (D), candidate confidence (E), and the final sites (F).

## 2 Results

### 2.1 A one-step generator of ordered water conditioned on the molecular surface

MasifWater represents the solute twice (Fig. 1A). The first representation is the solvent-excluded surface, computed with the MaSIF pipeline for every component of the molecule, internal cavities included, and described at each vertex by six geometric and chemical features: mean and Gaussian curvature, shape index, electrostatics, hydrogen-bond potential and hydropathy[27, 30]. A graph transformer on the geodesic neighbourhood of each vertex turns these into a vertex embedding. The second representation is the set of heavy atoms of the protein and of any bound ligand, each described by its element, its donor and acceptor character and its bonding, without residue identity; an equivariant graph network encodes them, and every vertex attends to its nearest atoms. The model reads neither the sequence nor a language-model embedding.

Candidate positions are seeded from the geometry of the solute alone: along the vertex normals and around every polar atom, at most 8,000 seeds per structure. Each seed is displaced by Gaussian noise of one of six widths between 0.5 and 4.0 Å, and a single pass of an equivariant network, which reads the seed’s surface neighbourhood, its nearest atoms and the other candidates, moves it to its final position; the six noise levels give 48,000 candidates per structure in one step each (Fig. 1C,D). The generator is trained with a drifting field[26] (Fig. 1A, lower rail): for the candidates of a training structure, the field attracts each candidate towards the crystallographic waters and repels it from the other candidates, at five length scales between 0.1 and 1.5 Å, and the network is trained to move each candidate by this field. When the generated set and the waters have the same distribution the field vanishes. The repulsion matters for a problem whose answer is a set of sites: it keeps candidates from piling up on the waters that are easiest to find and spreads them over all of them.

A ranker then predicts, for every candidate, the distribution of its distance to the nearest ordered water from its own features, its neighbours and read-outs of the surface and atoms around it (Fig. 1A,E). Candidates are decoded into sites greedily: the most confident remaining candidate defines a site at the confidence-weighted mean of the candidates within 1.5 Å, and candidates closer than 2.2 Å to it are removed. Two further networks act on the decoded sites (Fig. 1A, right): each site reads its 32 nearest atoms and 16 nearest sites, and an offset model moves it by at most 1 Å while a rank model re-orders the sites. The four networks have 6.8, 0.34, 1.6 and 0.35 million parameters. On one A100 GPU, generation, scoring and decoding take 4.7 s per structure, and the two site models add 1.3 s on one CPU thread. On myoglobin (PDB 1A6K, outside the training data) the 48,000 candidates collapse onto the 174 crystallographic waters within one step, and the 174 most confident sites recover 67 % of them within 1.0 Å and 59 % within 0.5 Å (Fig. 1B–F).

MasifWater was trained on 54,559 crystal structures, of which 38,772 are PDB-REDO re-refinements of entries released up to April 2026, and its design decisions were made on a separate development list of 1,942 structures (Methods).

### 2.2 Accuracy on structures outside the training data and released after it

We compared MasifWater with WaterFlow[24], SuperWater[22], GalaxyWater-CNN[18] and HydraProt[19] on two test sets, running every method with its released code and weights on the same asymmetric unit, which is what is available for a predicted model or a design, and scoring every method in the same way (Methods). The *fair set* consists of 205 high-resolution structures that are absent from the training and validation lists of every method; the *temporal hold-out* consists of protein–ligand complexes released from 17 June 2026, after the training data of every method, of which 1,094 have predictions of all methods. Predicted sites were matched one-to-one to the crystallographic waters, and the headline metric is *F*_1_ at parity: the *N* most confident sites of a structure are scored against its *N* waters, which makes precision, recall and *F*_1_ equal and removes the choice of a threshold.

On the fair set MasifWater reaches an *F*_1_ of 0.638 within 1.0 Å and 0.508 within 0.5 Å, against 0.589 and 0.431 for WaterFlow (paired difference +0.049 [+0.043, +0.055] and +0.077 [+0.070, +0.085]; MasifWater is ahead on 91 % and 97 % of the structures) (Fig. 2A–C,G; Table 1). Its lead over SuperWater, both networks of GalaxyWater-CNN and HydraProt is 0.07 to 0.22 in *F*_1_. At matched coverage the difference is as clear: at 40 % of the waters, 0.856 of the sites of MasifWater lie within 1.0 Å of one, against 0.821 for WaterFlow and 0.739 for SuperWater, and within 0.5 Å MasifWater keeps a precision of 0.694 at 40 % coverage, a level that SuperWater and GalaxyWater-CNN do not reach at any threshold. The sites of MasifWater are also the most accurately placed: among the sites matched within 1.0 Å, the median distance to the water is 0.28 Å, against 0.32 Å for WaterFlow and 0.35 to 0.47 Å for the other methods, and the lead over WaterFlow is positive at every match radius between 0.25 and 2.0 Å (Supplementary Fig. S3).

**Table 1:** Accuracy on the two test sets. *F*_1_ at parity and precision at 30, 40 and 50 % coverage (*P*_30_, *P*_40_, *P*_50_) within 1.0 and 0.5 Å; the last column is the paired difference in *F*_1_. n.r., the coverage is not reached at any threshold. Highest value of each column in bold. Every method was given the asymmetric unit; WaterFlow was run without crystal-lattice input.

|  | 1.0 Å |  |  |  | 0.5 Å |  |  | MasifWater − method |
| Method | *F*<sub>1</sub> | *P*<sub>30</sub> | *P*<sub>40</sub> | *P*<sub>50</sub> | *F*<sub>1</sub> | *P*<sub>30</sub> | *P*<sub>40</sub> | *F*<sub>1</sub> (1.0 / 0.5 Å) |
|---|---|---|---|---|---|---|---|---|
| *Fair set: outside the training and validation data of every method (*205 *structures)* |  |  |  |  |  |  |  |  |
| MasifWater | **0.638** | **0.913** | **0.856** | **0.780** | **0.508** | **0.807** | **0.694** | — |
| SuperWater | 0.544 | 0.827 | 0.739 | 0.619 | 0.350 | 0.475 | n.r. | +0.093 / +0.158 |
| GalaxyWater-CNN (protein) | 0.517 | 0.752 | 0.664 | 0.545 | 0.288 | 0.261 | n.r. | +0.120 / +0.220 |
| GalaxyWater-CNN (compound) | 0.563 | 0.821 | 0.745 | 0.647 | 0.338 | 0.429 | n.r. | +0.074 / +0.169 |
| HydraProt | 0.536 | 0.749 | 0.670 | 0.573 | 0.379 | 0.527 | 0.328 | +0.101 / +0.129 |
| WaterFlow | 0.589 | 0.890 | 0.821 | 0.725 | 0.431 | 0.735 | 0.548 | +0.049 / +0.077 |
| *Temporal hold-out: released after the training data of every method (*1,094 *structures)* |  |  |  |  |  |  |  |  |
| MasifWater | **0.565** | **0.802** | **0.721** | 0.633 | **0.466** | **0.699** | **0.574** | — |
| SuperWater | 0.450 | 0.598 | 0.521 | 0.436 | 0.312 | 0.337 | n.r. | +0.115 / +0.154 |
| GalaxyWater-CNN (protein) | 0.450 | 0.579 | 0.527 | 0.455 | 0.255 | 0.247 | n.r. | +0.115 / +0.210 |
| GalaxyWater-CNN (compound) | 0.502 | 0.679 | 0.614 | 0.527 | 0.313 | 0.361 | 0.156 | +0.064 / +0.153 |
| HydraProt | 0.454 | 0.588 | 0.519 | 0.447 | 0.349 | 0.441 | 0.321 | +0.111 / +0.116 |
| WaterFlow | 0.555 | 0.795 | 0.720 | **0.637** | 0.443 | 0.693 | 0.559 | +0.011 / +0.022 |

**Figure 2:**
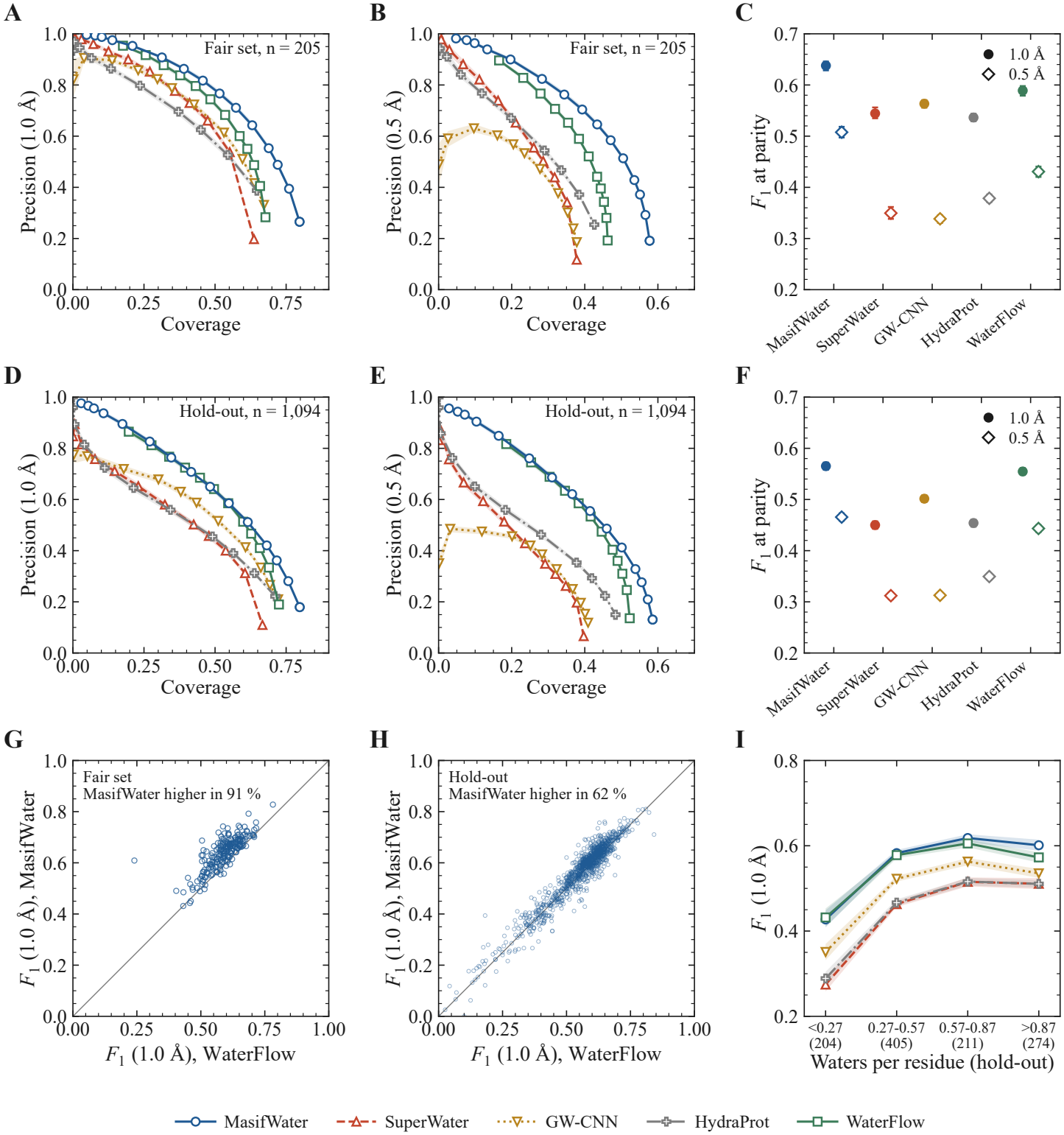
Accuracy on the two test sets. **A**–**C**, Fair set (205 structures outside the training and validation data of every method). **D**–**F**, Temporal hold-out (1,094 structures released after the training data of every method and predicted by all of them). **A**,**B**,**D**,**E**, Precision against coverage of the crystallographic waters within 1.0 Å and 0.5 Å, traced by the confidence threshold of each method; bands, 95 % bootstrap intervals over structures. **C**,**F**, *F*_1_ at parity (filled, 1.0 Å; open, 0.5 Å) with 95 % intervals. **G**,**H**, Per-structure *F*_1_ within 1.0 Å of MasifWater against WaterFlow. **I**, *F*_1_ within 1.0 Å on the hold-out by crystallographic waters per residue, cut at the quartiles of the development list (number of structures in brackets). Every method sees the asymmetric unit only; predicted sites farther than 5 Å from the solute are removed for every method. GW-CNN, GalaxyWater-CNN (compound network).

The order of the methods is the same on the temporal hold-out (Fig. 2D–F,H). MasifWater reaches 0.564 and 0.464 on the 1,126 structures for which it was run, +0.010 [+0.008, +0.012] and +0.022 [+0.020, +0.024] above WaterFlow on the same structures, and 0.06 to 0.21 above the earlier predictors. The two sets differ in how much ordered water their crystals resolve: the fair set is drawn from a benchmark of high-resolution, water-rich structures (median 1.21 modelled waters per residue), whereas the hold-out spans resolutions up to 2.5 Å and between 0.02 and 1.7 waters per residue (median 0.52). The lead of MasifWater grows with the amount of ordered water that a structure resolves: grouped by crystallographic waters per residue, it reaches +0.029 within 1.0 Å and +0.046 within 0.5 Å in the densest quarter of the hold-out (Fig. 2I; Table 2).

**Table 2:** Temporal hold-out by sequence identity, resolution and water density. Mean per-structure *F*_1_ at parity and the paired difference with 95 % bootstrap intervals. Identity: highest sequence identity of any chain of a structure to any chain of the method’s training data (MMseqs2, alignment covering at least half of the query). Water density: crystallographic waters per residue, cut at the quartiles of the development list.

|  |  | *F*<sub>1</sub> at parity (1.0 / 0.5 Å) |  | MasifWater − WaterFlow |  |
| Stratum | *n* | MasifWater | WaterFlow | 1.0 Å | 0.5 Å |
|---|---|---|---|---|---|
| *Identity to the training data of MasifWater* |  |  |  |  |  |
| <30 % | 108 | 0.567 / 0.465 | 0.556 / 0.444 | +0.011 [+0.005, +0.016] | +0.021 [+0.015, +0.027] |
| 30–90 % | 368 | 0.563 / 0.459 | 0.555 / 0.442 | +0.008 [+0.005, +0.011] | +0.017 [+0.013, +0.020] |
| ≥90 % | 618 | 0.566 / 0.470 | 0.554 / 0.444 | +0.012 [+0.009, +0.015] | +0.026 [+0.022, +0.030] |
| *Identity to the training data of WaterFlow* |  |  |  |  |  |
| <30 % | 111 | 0.573 / 0.471 | 0.561 / 0.451 | +0.012 [+0.007, +0.017] | +0.020 [+0.014, +0.026] |
| 30–90 % | 420 | 0.562 / 0.462 | 0.558 / 0.451 | +0.005 [+0.002, +0.008] | +0.011 [+0.007, +0.014] |
| ≥90 % | 563 | 0.566 / 0.468 | 0.551 / 0.436 | +0.014 [+0.012, +0.017] | +0.031 [+0.028, +0.035] |
| *Resolution (Å)* |  |  |  |  |  |
| < 1.6 | 313 | 0.621 / 0.511 | 0.602 / 0.475 | +0.019 [+0.015, +0.022] | +0.036 [+0.032, +0.041] |
| 1.6–2.0 | 434 | 0.586 / 0.489 | 0.575 / 0.467 | +0.011 [+0.007, +0.014] | +0.022 [+0.018, +0.026] |
| ≥ 2.0 | 347 | 0.489 / 0.395 | 0.486 / 0.385 | +0.003 [−0.001, +0.007] | +0.011 [+0.006, +0.015] |
| *Crystal waters per residue* |  |  |  |  |  |
| < 0.27 | 204 | 0.427 / 0.369 | 0.432 / 0.371 | −0.005 [−0.011, +0.002] | −0.003 [−0.010, +0.004] |
| 0.27–0.57 | 405 | 0.583 / 0.483 | 0.578 / 0.469 | +0.005 [+0.002, +0.007] | +0.015 [+0.011, +0.018] |
| 0.57–0.87 | 211 | 0.618 / 0.520 | 0.605 / 0.490 | +0.013 [+0.009, +0.016] | +0.030 [+0.026, +0.035] |
| ≥ 0.87 | 274 | 0.601 / 0.470 | 0.573 / 0.424 | +0.029 [+0.025, +0.032] | +0.046 [+0.042, +0.051] |

### 2.3 The advantage holds at every level of sequence identity

A random division of the Protein Data Bank leaves most test proteins with a close relative in the training set, and the reported accuracy of a predictor of hydration can depend strongly on it[24]. We therefore measured the identity of every test structure to the training data of both methods. Of the 205 structures of the fair set, 183 share a chain at least 90 % identical to one in the training data of MasifWater and 154 to one in the training data of WaterFlow. On the temporal hold-out the corresponding numbers are 629 and 572 of 1,127, and 120 structures have no chain more than 30 % identical to any in the training data of MasifWater (Methods).

The lead of MasifWater over WaterFlow is the same with and without such relatives (Table 2). On the hold-out it is +0.011 within 1.0 Å and +0.021 within 0.5 Å for the 108 structures below 30 % identity to its training data, and +0.012 and +0.026 for the 618 at 90 % or above; stratified by identity to the training data of WaterFlow instead, it is +0.012 and +0.020 for the structures WaterFlow has least seen. The accuracy of MasifWater itself is flat across the strata (0.567 below 30 %, 0.566 at 90 % or above): a model that reads the surface and the elements, and no sequence, has little to gain from having seen a relative. What sets the size of the lead is the quality of the reference. It is largest for structures solved at better than 1.6 Å (+ 0.019 and +0.036), where the modelled waters are most numerous and most certain.

### 2.4 Which waters are found

To see where the accuracy comes from, we followed each of the 282,913 crystallographic waters of the hold-out through the parity read-out of every method (Table 3). For all five methods recovery falls with the B-factor of a water and rises with the number of protein or ligand N and O atoms within hydrogen-bond distance and with burial: MasifWater finds 0.833 of the waters with B below 20 Å^2^ and 0.410 of those above 40 Å^2^, and 0.904 of the waters with four or more polar partners on the solute but 0.261 of those with none.

**Table 3:** Which waters are found (temporal hold-out, 1,094 structures, 282,913 crystallographic waters). Fraction of the waters of a class matched within 1.0 Å by the parity read-out of each method; %, share of all waters. The difference MasifWater − WaterFlow carries a 95 % bootstrap interval over structures. Ligand: a hetero group of at least eight heavy atoms that is not a buffer component, an ion or a modified residue. GW-CNN, GalaxyWater-CNN (compound network).

|  |  | Recall at parity, 1.0 Å |  |  |  |  |  |
| Water class | % | MasifWater | WaterFlow | SuperWater | GW-CNN | HydraProt | MasifWater − WaterFlow |
|---|---|---|---|---|---|---|---|
| *B-factor (Å<sup>2</sup>)* |  |  |  |  |  |  |  |
| < 20 | 13 | **0.833** | 0.818 | 0.708 | 0.791 | 0.739 | +0.015 [+0.012, +0.018] |
| 20–30 | 23 | **0.743** | 0.728 | 0.611 | 0.689 | 0.624 | +0.015 [+0.012, +0.019] |
| 30–40 | 28 | **0.636** | 0.618 | 0.509 | 0.569 | 0.516 | +0.018 [+0.015, +0.021] |
| ≥ 40 | 36 | **0.410** | 0.392 | 0.331 | 0.356 | 0.333 | +0.018 [+0.015, +0.021] |
| *Protein or ligand N, O within 3.5 Å* |  |  |  |  |  |  |  |
| 0 | 17 | **0.261** | 0.228 | 0.156 | 0.216 | 0.083 | +0.033 [+0.029, +0.037] |
| 1 | 38 | **0.550** | 0.538 | 0.470 | 0.483 | 0.456 | +0.012 [+0.009, +0.015] |
| 2 | 24 | **0.724** | 0.709 | 0.595 | 0.667 | 0.647 | +0.015 [+0.012, +0.018] |
| 3 | 12 | **0.823** | 0.803 | 0.664 | 0.774 | 0.742 | +0.019 [+0.015, +0.023] |
| ≥ 4 | 8 | **0.904** | 0.896 | 0.764 | 0.860 | 0.832 | +0.008 [+0.004, +0.012] |
| *Other crystal waters within 3.5 Å* |  |  |  |  |  |  |  |
| 0 | 33 | **0.549** | 0.546 | 0.485 | 0.498 | 0.524 | +0.003 [+0.000, +0.005] |
| 1 | 36 | **0.610** | 0.596 | 0.505 | 0.552 | 0.517 | +0.014 [+0.011, +0.016] |
| 2 | 21 | **0.657** | 0.621 | 0.506 | 0.595 | 0.489 | +0.037 [+0.033, +0.040] |
| ≥ 3 | 10 | **0.658** | 0.621 | 0.454 | 0.600 | 0.411 | +0.037 [+0.031, +0.043] |
| *Burial (heavy atoms within 8 Å)* |  |  |  |  |  |  |  |
| Q1 exposed | 24 | **0.233** | 0.224 | 0.199 | 0.167 | 0.212 | +0.009 [+0.006, +0.012] |
| Q2 | 25 | **0.561** | 0.533 | 0.480 | 0.485 | 0.480 | +0.028 [+0.023, +0.032] |
| Q3 | 26 | **0.729** | 0.704 | 0.592 | 0.675 | 0.584 | +0.025 [+0.022, +0.028] |
| 75–90 % | 15 | **0.844** | 0.832 | 0.667 | 0.807 | 0.683 | +0.012 [+0.008, +0.015] |
| top 10 % | 10 | 0.920 | **0.922** | 0.717 | 0.895 | 0.779 | −0.002 [−0.005, +0.002] |
| *Distance to the nearest ligand atom (Å)* |  |  |  |  |  |  |  |
| <5 (pocket) | 5 | **0.655** | 0.655 | 0.417 | 0.644 | 0.403 | +0.000 [−0.007, +0.007] |
| 5–10 | 10 | **0.682** | 0.669 | 0.535 | 0.629 | 0.573 | +0.013 [+0.008, +0.018] |
| ≥ 10 or no ligand | 85 | **0.592** | 0.573 | 0.493 | 0.532 | 0.501 | +0.019 [+0.017, +0.021] |

MasifWater has the highest recall of the five methods in 20 of the 21 classes of Table 3, and in all of them on the fair set (Supplementary Fig. S5). Against WaterFlow it is ahead in 18 classes and level in the other three, and it gains most in the outer layers of the hydration shell, which are the hardest to place. It recovers more of the waters that are held by other waters rather than by the solute: +0.033 for waters with no polar partner on the solute, and +0.037 and +0.037 for waters with two and with three or more crystallographic waters within 3.5 Å.

It also recovers more of the waters whose B-factor is high relative to the protein (+0.031 and +0.028 above 1.5 and 2.2 times the protein’s median). For the most buried waters and those next to a ligand, which every method finds most easily, the two are level. In ligand-binding sites both are well ahead of SuperWater (0.417) and HydraProt (0.403), and the compound network of GalaxyWater-CNN, which was trained on protein–ligand complexes, comes close (0.644).

### 2.5 What the two stages contribute

Two observations from the development of MasifWater explain its design; they were made on the validation and development lists only (Supplementary Note 2). First, the drifting generator proposes better candidates than a flow-matching generator with the same encoders, trained on the same data. After 25 epochs, ranking its candidates with an oracle that knows the distance to the nearest water would give an *F*_1_ of 0.90 within 1.0 Å and 0.70 within 0.5 Å, against 0.78 and 0.51 for flow matching integrated over ten steps, and with its own confidence the drifting generator is +0.037 [+0.033, +0.042] higher within 1.0 Å (Supplementary Note 2). Its candidates are spread around each water rather than concentrated on it (the density at the centre of a cluster is 156 against 367 points per Å^3^), and a decoding rule that merges candidates by single linkage, adequate for the concentrated clouds of flow matching, joins neighbouring waters into one site: decoding the same cloud at local peaks of the confidence raised *F*_1_ early in training from 0.302 to 0.394. Second, accuracy is decided by selection, not by proposals. Already for a drifting generator trained on the smaller, original division of the data, the candidates came within 1.0 Å of all but 2.3 % of the waters of the development list (9.7 % for flow matching), so that what limits the model is the choice and the placement of sites among them.

The second stage addresses exactly this, and its effect on the test sets divides cleanly between the two radii. The rank model, which re-orders the decoded sites, adds +0.0171 within 1.0 Å on the fair set and +0.0156 on the hold-out; the offset model, which moves them, adds a further +0.0327 and +0.0176 within 0.5 Å but little within 1.0 Å (Supplementary Table S2). The output of the ranker alone is already ahead of WaterFlow on the fair set (+0.026 and +0.034), and the two site models establish the lead on the hold-out.

### 2.6 The confidence recovers the physics of ordered hydration

A model that reads the molecular surface should place water where the surface orders it. To see what MasifWater has learned, we read the six surface features at every predicted site of the 1,942 structures of the development list, exactly as the generator reads them, and compared them with the same features at the crystallographic waters and at water-sized probes placed at random on the same surfaces (Fig. 3; Methods). Two quantities carry almost all of what the surface tells the confidence: the mean curvature (held-out *R*^2^ of 0.36; the shape index carries the same information) and the magnitude of the hydrogen-bond potential (0.06), whereas electrostatics and hydropathy explain less than one per cent. These are the two ways in which a solute orders a water molecule: confinement, in a concave groove that restricts where the water can sit, and anchoring, by the hydrogen-bond donors and acceptors that hold it there.

**Figure 3:**
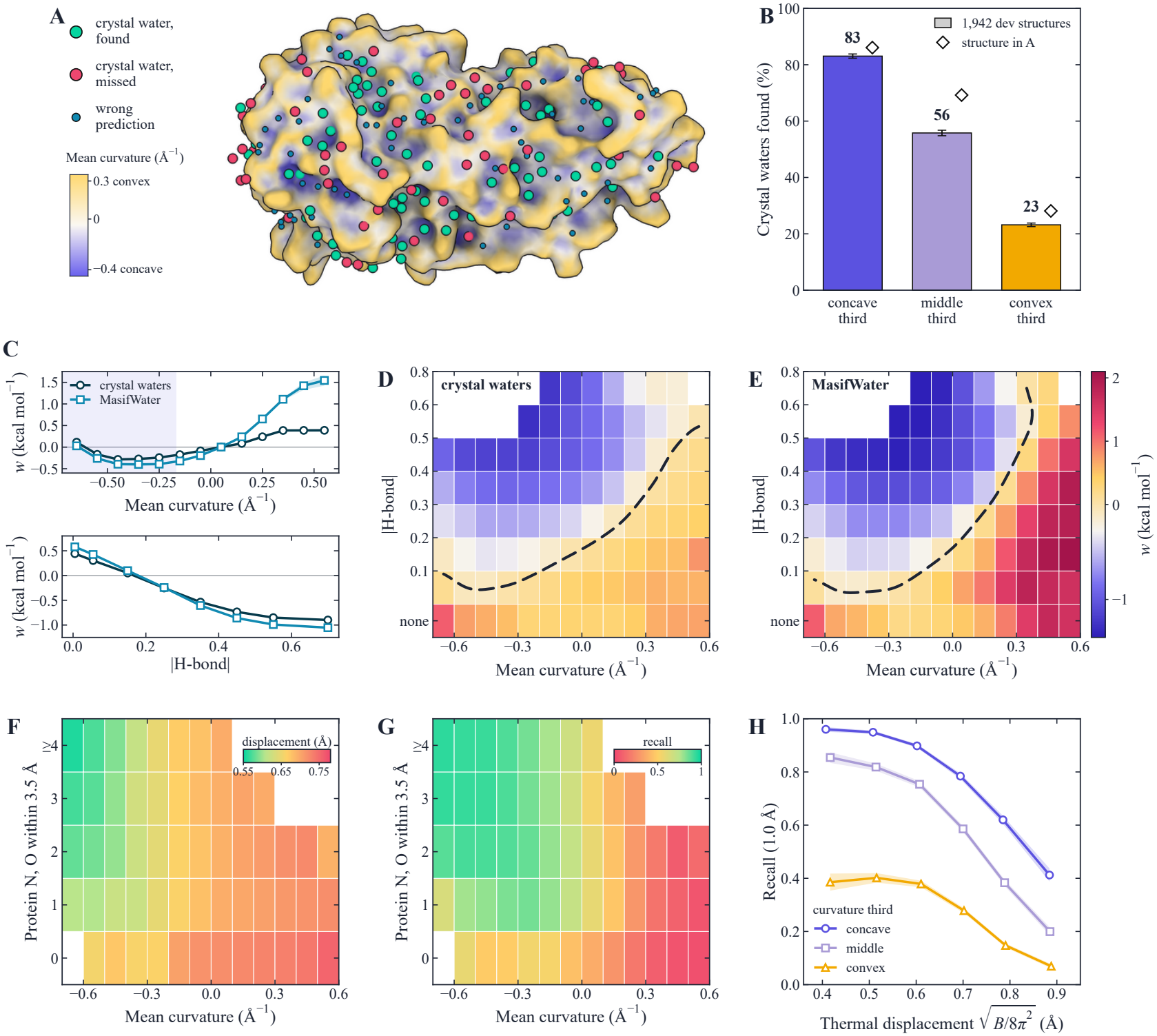
Confinement and anchoring: the physics behind the confidence of MasifWater. Development list (1,942 structures, 535,376 crystallographic waters). Mean curvature (Å^−1^; negative, concave) and the magnitude of MaSIF’s hydrogen-bond feature are read at each point as the generator reads them. Predictions are the *N* most confident sites; a water is found when one of them is matched to it within 1.0 Å. Statistical potential *w* = −*kT* ln (*ρ* / *ρ*_surface_) with *ρ* the share of waters or of predictions in a bin and *ρ*_surface_ the share of water-sized probes on the surface (*kT* = 0.593 kcal mol^−1^); a log-density in energy units, not a measured free energy. **A**, Development structure 5NIY, chosen by a fixed rule (single chain, 150–350 residues, *F*_1_ closest to the median); surface coloured by mean curvature; crystallographic waters found and missed, and predictions that match no water. **B**, Share of the crystallographic waters found in the thirds of mean curvature (mean over structures; diamonds, the structure of A). **C**, Statistical potential of crystallographic waters and of the predictions along mean curvature (top; shaded, the concave third) and the hydrogen-bond feature (bottom). **D**,**E**, The same in the plane of the two features; dashed, *w* = 0. **F**, Median thermal displacement 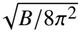 of the waters over mean curvature and the number of solute N and O atoms within 3.5 Å. **G**, Recall within 1.0 Å over the same plane. **H**, Recall against thermal displacement in the three curvature thirds. Bands and bars, 95 % bootstrap intervals over structures.

#### An effective potential on the scale of *kT*

Written as a statistical potential, *w* = −*kT* ln (*ρ* / *ρ*_surface_), the densities of the crystallographic waters and of the predictions can be compared on one energy scale (Fig. 3C–E). Along the hydrogen-bond feature the potential of the waters falls by 1.34 kcal mol^−1^, or 2.3 *kT*, from positions with no donor or acceptor within reach to the strongest ones, a ten-fold change in population, and the potential of MasifWater follows it within 0.16 kcal mol^−1^ over the whole range. Along the mean curvature the potential of the waters is not monotonic: it is lowest, −0.28 kcal mol^−1^, at about −0.45 Å^−1^, the curvature of a groove little wider than one water molecule (a radius of curvature of two to three ångströms), and rises again in the tightest pockets ( +0.11 at −0.65 Å^−1^). MasifWater reproduces both the minimum and the rise ( −0.40 at −0.35 Å^−1^; +0.03 in the tightest pockets). In the plane of the two features the two potentials have the same shape (*r* = 0.92 over 94 bins), and over the concave half of the surface they agree bin by bin, with a mean absolute difference of 0.12 kcal mol^−1^ (0.2 *kT*; *r* = 0.998). The line *w* = 0, on which a position is as likely to hold a water as a random point of the surface, runs diagonally through this plane (Fig. 3D,E): in a groove a weak hydrogen-bond partner suffices, whereas on a flat or convex patch only a strong one does. Confinement and anchoring thus compensate for each other, and MasifWater has learned the rate of exchange between them from coordinates alone, without an energy function.

#### Order follows the same two variables

Confinement and anchoring also set how well a water is ordered. The median thermal displacement 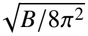 of the crystallographic waters falls from 0.75 Å on convex patches without a polar partner to 0.56 Å in grooves with four or more (Fig. 3F), and the recall of MasifWater over the same plane mirrors it (*r* = −0.88 between the two maps; Fig. 3G): the model finds water where water is ordered. Confinement is the stronger determinant. In the concave third of the surface MasifWater recovers 83 % of the crystallographic waters with the parity read-out (Fig. 3B), and 96 % of the best ordered among them (thermal displacement of 0.30 to 0.45 Å); at every level of thermal displacement a water in a groove is recovered far more often than an equally mobile water on a convex patch (Fig. 3H). The distinction is physical. A water in a groove is positioned by the solute, which the model sees. A water on an exposed, convex patch touches few solute atoms, is more mobile (median displacement 0.71 against 0.62 Å) and owes its position to neighbouring waters and, in a crystal, to neighbouring molecules; MasifWater commits to a site only where the solute determines it. The confidence of MasifWater can therefore be read as the degree to which the solute alone fixes a water, which is the quantity of interest before a ligand or a binding partner is present.

### 2.7 Waters between protein chains

Of the 1,942 structures of the development list, 1,044 contain two or more protein chains. Waters that lie within 4 Å of two chains are predicted better than the other waters of the same structures: *F*_1_ of 0.568 and 0.466 against 0.520 and 0.431 (paired difference +0.041 [+0.031, +0.052] and +0.030 [+0.020, +0.041] over 1,007 structures). The predicted interface sites are more precise, not more numerous, at the same recall (0.79 against 0.76). This is the physics of the previous section at work: an interface water sits in a groove between two surfaces and is anchored from both sides, the confined and anchored environment in which the confidence of MasifWater is highest. A model trained on whole structures thus handles the water between chains without special treatment, which is the situation that matters for the design of binders.

### 2.8 Interface water before the partner arrives

A designer of protein binders has the target and no binder. Which of the waters that will lie between the two proteins can be known at that point? We first took, from the development list, the 10 complexes in which a smaller protein binds a larger one on one face (rules fixed beforehand; Methods), removed the binder, recomputed the surface of the target chain alone and predicted its hydration. Of the 78 crystallographic waters that hydrogen-bond to both chains, MasifWater places a site within 1.0 Å of 20 (25.6 %) without ever seeing the binder, against 3.6 % for the same number of water-sized probes drawn at random inside the same interface, and 90.2 % once the complex is given; the waters more than 6 Å from the binder are recovered at least as well from the target alone as from the complex (difference +0.033 [+0.015, +0.047]).

A target cut out of a complex has already adapted to its partner. For an independent test we therefore turned to the Protein–Protein Docking Benchmark 5.5[31, 32], which pairs each complex with crystal structures of its unbound components. Rules fixed before any prediction (both crystals at 2.5 Å or better with modelled water, at least five bridging waters, neither entry in the training or validation lists; Methods) left 33 targets of 25 complexes with 378 bridging waters. Each target was given to MasifWater in three forms: the unbound crystal structure, the bound structure with the partner deleted, and the complex. All three predictions were scored against the same bridging waters of the complex, after superposition on the backbone around each water, with a read-out fixed in advance (0.57 sites per residue, the median water content of the development list) (Fig. 4).

**Figure 4:**
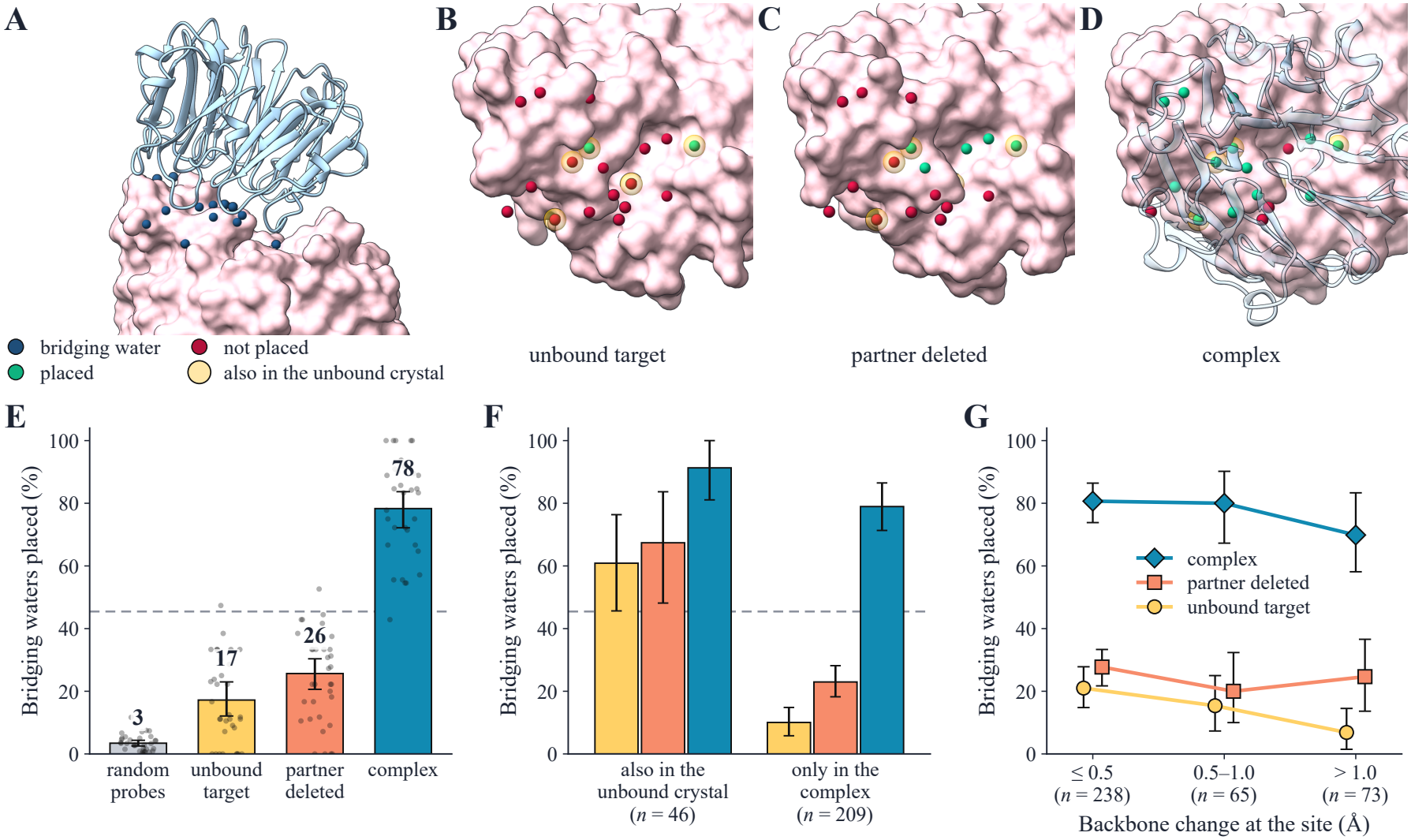
Interface water before the partner arrives. 33 targets of 25 complexes of the Protein–Protein Docking Benchmark 5.5 with an independently solved unbound structure. **A**, TEM-1 *β*-lactamase (surface) with its inhibitor protein BLIP-II (ribbon; PDB 1JTD) and the 18 crystallographic waters that hydrogen-bond to both. **B**–**D**, The enzyme seen from the side of the inhibitor, with the same waters: green, MasifWater placed a site within 1.0 Å; crimson, it did not; ring, the crystal of the free enzyme (PDB 1BTL) has a water at this position. Input to MasifWater: the unbound crystal structure (B), the bound structure with the partner deleted (C) and the complex (D). **E**, Bridging waters placed from each input and by water-sized probes drawn at random in the same interface; points, single targets. **F**, The same for the bridging waters that the unbound crystal also contains and for the others (positions without a neighbouring molecule in the unbound crystal). **G**, The same against the displacement of the backbone around the water between the unbound and the bound target. Dashed, recall of all crystallographic waters of the unbound structures with the same read-out. Bars, 95 % bootstrap intervals over complexes. The example was chosen by a rule on the two crystals alone (Supplementary Note 8).

From the unbound structure MasifWater places 17.2 % [12.1, 23.0] of the bridging waters, five times the random level of 3.4 %; from the bound structure without its partner 25.7 % [20.6, 30.4], the same quarter as in the development complexes; and from the complex 78.3 % [72.2, 83.7] (Fig. 4E). The two steps separate two contributions. The change of conformation on binding accounts for +8.5 percentage points [+4.6, +12.3]: where the backbone around a water moves by less than 0.5 Å the unbound structure gives 21.0 % against 27.7 %, and where it moves by more than 1 Å, 6.8 % against 24.7 % (Fig. 4G). The geometry of the partner accounts for +52.6 points [+46.9, +58.9], the larger share: most of the water of an interface is positioned by both surfaces together.

The part that the target positions alone is present before binding, and the crystals show it directly. Of the bridging waters, 64 (16.9 %) have a water at the same position, within 1.0 Å, in the independent crystal of the unbound target, 46 of them at positions where that crystal has no neighbouring molecule. Given the unbound structure, MasifWater places 60.9 % of these pre-existing waters, against 45.5 % for all waters of the same unbound crystals and 10.0 % for the bridging waters that the unbound crystal does not show (Fig. 4F); 58.5 % of everything it places at the future interface is water that the unbound crystal contains. In the complex of TEM-1 *β*-lactamase with its inhibitor protein BLIP-II, 5 of the 18 bridging waters are seen in the crystal of the free enzyme; from the free enzyme MasifWater places 2, both among these, and from the complex 14 (Fig. 4A–D).

The water of a protein–protein interface is thus of two kinds, which are the two regimes of the previous sections. One kind sits in grooves of the target and is anchored by it; it precedes the partner, and MasifWater identifies it from the unbound structure. The other is created between the two surfaces, and MasifWater places four fifths of it once a partner, or a designed binder, is in place. Read before design, the hydration map tells which waters of a target a binder should retain and satisfy; read after it, which waters the new interface will hold.

## 3 Discussion

MasifWater places ordered water more accurately than the available learned predictors on structures that none of them has seen, and on structures released after all of their training data, when every method is given the same asymmetric unit. It does so from the molecular surface and an element-level description of the atoms, without the sequence, and with a generator that takes a single step. Its advantage over WaterFlow, the strongest of the predictors compared, holds at every level of sequence identity to the training data, is largest at 0.5 Å, where the position rather than the presence of a water is tested, and lies in the outer layers of the hydration shell: waters held by other waters and waters that are less well ordered than the protein around them.

Three features of the design account for this, and each follows from treating hydration as a set of discrete sites rather than as a density. The drifting objective attracts candidates to waters and repels them from one another, which spreads the candidates over all sites of a structure, including the weakly held ones, instead of concentrating them on the easy ones. Decoding at local peaks of the confidence respects that spread, where clustering by single linkage merges neighbouring waters into one site. And because nearly every water is reached by some candidate, the remaining work is selection, which the second stage carries out on the decoded sites themselves: one model moves each site using the atoms and sites around it, and another re-orders them. The division of labour between the two is clean, the rank model acting mostly within 1.0 Å and the offset model within 0.5 Å.

The model also shows what determines ordered hydration as read from a molecular surface. Its confidence is, to a good approximation, a function of two physically meaningful quantities, the concavity of the surface, which confines a water, and the hydrogen-bond capacity around it, which anchors one, and the effective potential that it assigns to them is that of the crystallographic waters: within 0.16 kcal mol^−1^ along the hydrogen-bond coordinate and within 0.2 *kT* over the concave half of the surface, including the optimum at the curvature of a groove one water molecule wide. Three conclusions follow. First, the energy scale of surface hydration is small, about 2.3 *kT* between the weakest and the strongest anchoring: an ordered water is a shift in population rather than a bound ligand, and its position is decided by geometry as much as by chemistry. Second, confinement and anchoring are exchangeable. The line of neutral preference runs diagonally through the plane of the two, which is why an apolar groove can hold an ordered water and a polar but exposed patch need not. Third, the waters of a structure divide into those that the solute positions and those that the solvent network positions. MasifWater recovers the former almost completely, 83 % in the concave third of the surface and 96 % of the best ordered among them, and its confidence falls where the solute determines less. That it nevertheless leads WaterFlow in the outer layers of the hydration shell is consistent with the design: the repulsive term of the drifting objective keeps candidates on the weakly held sites, and the site models read each site in the context of its neighbours.

The same division appears at protein–protein interfaces, where it has a practical meaning. With independently solved unbound structures we could separate the water of an interface into the part that the target positions by itself and the part that the two surfaces create together. The first part is seen in the crystals of the unbound targets, and MasifWater recovers 61 % of it from the unbound structure alone; the second needs the partner, and MasifWater places 78 % of all bridging waters once the partner is given. A designer can therefore read the hydration map twice: on the target alone, to find the ordered waters that a binder will meet and should retain rather than displace, and on a designed complex, to see which waters the new interface will hold.

### Limitations and outlook

MasifWater places oxygen atoms only, without the orientation of the water, and it was trained and tested on crystal structures, whose deposited waters are themselves an imperfect reference; cryo-EM models and predicted structures remain to be tested. Its accuracy is lowest where the solute determines least: on convex regions of the surface, where its effective potential rises more steeply than that of the crystallographic waters (1.54 against 0.39 kcal mol^−1^) and 23 % of the waters are found, and in the most water-sparse structures, where it is level with WaterFlow. It reads the asymmetric unit only: given the crystal lattice, WaterFlow reaches 0.666 and 0.507 on the fair set and 0.602 and 0.490 on the hold-out, ahead of MasifWater within 1.0 Å. The lattice, and the waters that the model has already placed, are therefore the most direct inputs to add. The drifting generator was compared with flow matching on the smaller original division of the data only, so that the contributions of the larger training set and of the new generator to the final accuracy are not separated. Finally, the molecular surface has to be computed before a prediction (about a minute on a CPU), and whether the hydration map can also rank docked poses remains to be tested with realistic decoys.

## 4. Methods

### 4.1 Data

#### Structures

The training data combine three sources. The first is the SuperWater data set: X-ray structures solved at 1.5 Å or better, with 100 to 500 residues and more than 0.6 waters per residue, of which we used the training and validation parts of the published division[22]. The second is a set of 2,133 protein–ligand complexes with modelled water. The third consists of 42,959 PDB-REDO re-refinements[33] of X-ray entries with a resolution of 2.5 Å or better and modelled water, released up to 22 April 2026: the entries of WaterFlow’s training lists that are not in the SuperWater data set, and protein–small-molecule complexes from public lists (RCSB search, PLINDER, BioLiP, Binding MOAD and others). Every entry was prepared in the same way. The solute consists of the polypeptide and every hetero group except water; alternative conformations were reduced to the first; the crystallographic waters 2.0 to 5.0 Å from the nearest solute heavy atom were kept and merged when closer than 1.0 Å, keeping the one with the lower B-factor. Entries with more than 1,500 or fewer than 40 residues, or fewer than ten waters, were not used.

#### Division

All lists were drawn at random, with rules fixed before each draw and a single draw each, and none was shaped by the test sets. The development list, on which every design decision was made, consists of the 568 entries of WaterFlow’s validation list that are in no other list of ours and of the 1,374 prepared entries released between 7 January and 10 June 2026, 1,942 in total. The validation set (5,892 structures; the first 800 of a fixed random order are scored after every epoch) consists of the validation part of the SuperWater data set and a random 9.7 % of the PDB-REDO entries. The training set consists of the remaining 54,559 structures. Within it, a random 30 % (16,368) provides the candidate sets on which the ranker is trained (16,364 in effect: the other 4 have no water that passes the target rule below, and so yield no training candidates); 1,024 structures outside these are monitored to select the epochs of the ranker and of the two site models; the offset model is trained on the training set without the monitored structures (53,535), and the rank model on the structures that the ranker has not seen (37,167). The lists are pairwise disjoint and share no entry, and no four-character PDB code, with either test set. Reported densities of water (waters per residue) are cut at the quartiles of the development list, 0.27, 0.57 and 0.87.

#### Training targets

The generator, the ranker and the site models are trained on the crystallographic waters with a B-factor below 40 Å^2^ in deposited entries and, in PDB-REDO entries, on the waters whose electron-density support EDIAm[34] is at least 0.4. Every evaluation counts all crystallographic waters.

#### Test sets

The *fair set* consists of the 205 structures of the SuperWater test set that appear in none of the training lists or the validation list of WaterFlow, after excluding 20 whose deposited asymmetric unit does not contain the coordinates of the data set[24]; none of them is in any list of ours. The *temporal hold-out* was built from the X-ray entries of public lists of protein–small-molecule complexes with a resolution of 2.5 Å or better, a protein entity, a ligand and modelled water, released on or after 17 June 2026. Release dates of every training and validation entry of the compared methods were taken from the RCSB data service: the latest are 22 April 2026 for MasifWater and for the large training list of WaterFlow, 10 June 2026 for its small list, 31 July 2024 for the SuperWater data set, 13 April 2022 for HydraProt and 30 October 2019 for GalaxyWater-CNN. The PDB-REDO models of these entries were prepared as the training entries, which left 1,127 structures; they were put in a random order fixed before any prediction was made. MasifWater produced predictions for 1,126 of them, and 1,094 have predictions of every method; the comparison with WaterFlow uses the former, the comparison of all methods the latter.

#### Sequence identity

Chain sequences were rebuilt from the prepared structures (chains of at least 20 residues) and searched with MMseqs2[35] (sensitivity 7.5, E-value below 10^−3^, at most 300 hits) against every chain of the training set of MasifWater and against the unique chain sequences of the training lists of WaterFlow. The identity of a test structure is the highest identity of any of its chains to any target chain over alignments that cover at least half of the query; structures without such an alignment have an identity of zero.

### 4.2 Representations

Solvent-excluded surfaces were computed with the MaSIF-neosurf pipeline[27, 30] for every connected component of the surface of the solute, so that internal cavities and channels carry vertices of their own; all hetero groups of an entry that touch the protein are merged into one pseudo-ligand whose bond orders and formal charges come from the Chemical Component Dictionary. Each vertex carries its position, its outward normal and the six MaSIF input features (mean curvature, Gaussian curvature, shape index, Poisson–Boltzmann electrostatics, hydrogen-bond potential and hydropathy), standardised with fixed constants, together with a flag that marks the vertices of internal components. Vertices are connected to their 16 nearest neighbours by geodesic distance, computed on the mesh up to 8 Å.

Every non-hydrogen solute atom is described by 26 features that contain no residue identity: the element (19 elements and a remainder class), flags for hydrogen-bond donors (N), acceptors (O) and weak acceptors (S), the number of covalently bonded heavy atoms, a metal flag and a flag that marks every atom outside the standard polypeptide residues, which also selects a separate entity embedding.

### 4.3 Model

#### Notation

A structure provides a surface graph with vertices *v* ∈ *V* at positions *p*_*v*_ ∈ ℝ^3^, unit normals *n*_*v*_, input features *f*_*v*_ ∈ ℝ^7^ (the six MaSIF features and the internal-component flag) and geodesic neighbourhoods *N* (*v*) of 16 vertices, and a set of heavy atoms *i* ∈ *A* at positions *r*_*i*_ with features *a*_*i*_ ∈ ℝ^26^. *ϕ* denotes a small multilayer perceptron (different for every use), RBF(·) an expansion in Gaussian radial basis functions, LN layer normalisation, [·, ·] concatenation and *K*_*k*_ (·) the *k* nearest neighbours of a point.

#### Surface encoder

Starting from 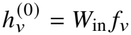, each of six pre-normalised graph-transformer layers (width 256, four heads *η*) updates the vertex embeddings by attention over the geodesic neighbourhood, biased by the geometry of each edge:

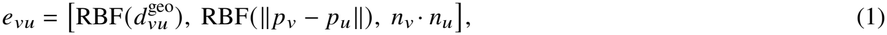

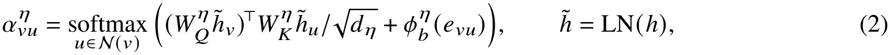

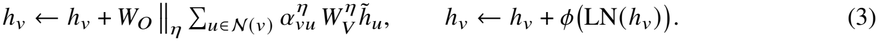

Geodesic Gaussian pooling adds a wider context, 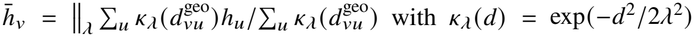 and *λ* = 2.0 and 4.5 Å.

#### Atom encoder and fusion

Atom embeddings 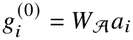 are updated by five E(*n*)-equivariant layers[36] on the 4.5 Å radius graph; because the atoms do not move, only the invariant part is used:

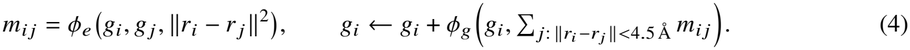

Each vertex reads its eight nearest atoms by attention with invariant edge features *c*_*vi*_ = [RBF(∥*r*_*i*_ − *p*_*v*_∥), (*r*_*i*_ − *p*_*v*_) · *n*_*v*_], the second term distinguishing atoms above the surface from atoms beside it, and the three streams are fused into the vertex embedding used by every later stage:

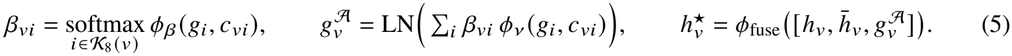

#### Seeds

Surface seeds lie 1.6 to 4.0 Å along the normal of each vertex. Atom seeds lie around each N and O atom of the solute, at 2.5, 2.8 and 3.1 Å along the direction pointing away from its bonded neighbours and on a 30^°^ cone around it (16 per atom), and at the midpoints of polar pairs 4 to 6 Å apart. Seeds are reduced to one per 0.7 Å grid cell and capped at 8,000 per structure, atom seeds first.

#### Generator

Every seed *s*_*i*_ is displaced by isotropic Gaussian noise, *a*_*i*_ = *s*_*i*_ + *σϵ*_*i*_ with *ϵ*_*i*_ ~ *N* (0, *I*_3_), and one pass of an equivariant refinement network maps the noised set to the candidates, {*x*_*i*_} = *f*_*θ*_ ({*a*_*i*_}; *σ, h*^★^, *A*). A candidate starts from 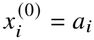 and 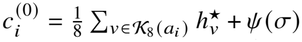, with *ψ* a Fourier embedding of the noise width. Its neighbours *N*_*i*_ are the other candidates within 3.2 Å, its eight nearest vertices and its eight nearest atoms, at positions *z* _*j*_ with embeddings *c* _*j*_ (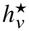 for vertices, *g* _*j*_ for atoms, which stay fixed). Three rounds (width 256) update the candidates in the manner of an E(*n*)-equivariant network:

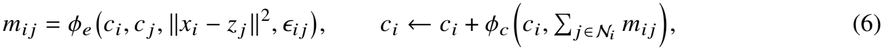

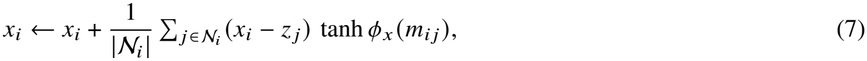

where the edge attributes *ϵ*_*i j*_ encode the type of the neighbour, and for atoms a radial-basis expansion of the distance and the cosine with the atom’s hydrogen-bond direction. Messages depend on distances only and coordinates move along difference vectors, so *f*_*θ*_ is equivariant to rotations and translations of the solute. A confidence logit ℓ_*i*_ = *ϕ*_ℓ_ (*c*_*i*_) predicts whether *x*_*i*_ lies within 1.0 Å of a water.

#### Drifting objective

For the candidates 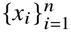 of a training structure and its target waters 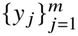, let ℓ_*iz*_ = −∥*x*_*i*_ − *z*∥/*τ* for every *z* in the joint set {*y* _*j*_} ∪ {*x*_*k*_}_*k*≠*i*_, and let 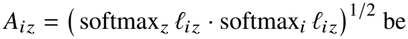 the kernel normalised over both axes[26]. The drifting field at length scale *τ* attracts each candidate to the waters and repels it from the other candidates,

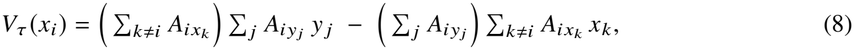

which vanishes when the candidates and the waters have the same distribution. The fields at *τ* = 0.1, 0.2, 0.3, 0.7 and 1.5 Å are each scaled to unit root-mean-square over the structure and summed, *V* = ∑_*τ*_ *V*_*τ*_ / ∥*V*_*τ*_ ∥_rms_, and the network is trained to move every candidate along the field,

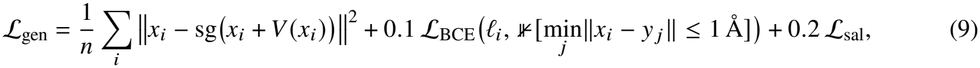

with sg the stop-gradient and ℒ_sal_ a focal loss on a per-vertex prediction of whether a water lies 1.0 to 3.5 Å above the vertex, which stabilises the encoders. During training *σ* ∼ 𝒰(0.5, 4.0) Å and at most 3,000 seeds per structure are used, drawn at random. At inference each seed is noised at six widths evenly spaced between 0.5 and 4.0 Å and moved once, giving *n* = 48,000 candidates per structure.

#### Ranker

With the generator fixed, each candidate *i* is described by a vector *u*_*i*_ (the mean 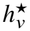 of its eight nearest vertices, the fraction of the other noise levels that placed a candidate within 1.0, 1.8 and 2.8 Å, the spread of the candidates of its seed, its distance to the surface, the cosine with the nearest normal and the number of atoms within 3.4 Å) and by attention read-outs 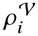 and 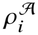 of its 32 nearest vertices and 24 nearest atoms. Three rotation-invariant message-passing layers (width 128) on the graph of the 16 nearest candidates, with edge features 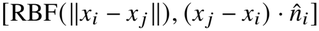, map 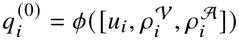 to *q*_*i*_, from which the ranker predicts a distribution *π*_*i*_ over 16 bins (centres *b*_*k*_) of the distance *d*_*i*_ to the nearest target water and a logit *r*_*i*_ for the candidate that a one-to-one assignment gives to a water within 1 Å:

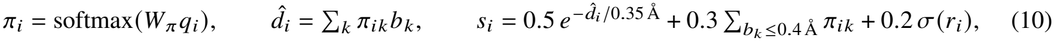

where *s*_*i*_ is the confidence used for decoding. The training loss is 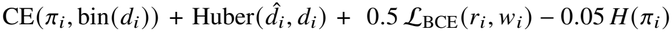, with *w*_*i*_ the winner label and *H* the entropy.

#### Decoding

Sites are extracted greedily from the candidate set *C*: with *i*^∗^ = arg max_*i*∈ *C*_ *s*_*i*_, the site is placed at the confidence-weighted mean 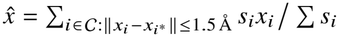 with confidence 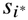, the candidates within 2.2 Å of 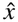 are removed from *C*, and the step is repeated until no candidate above the lowest threshold remains. At most 24,000 candidates are kept per structure.

#### Site models

Each decoded site *k* at position 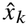 becomes a token 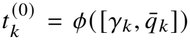, with *γ*_*k*_ 26 scalar descriptors of the site and its candidates and 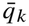 the ranker embedding pooled over the candidates within 1.2 Å. In every block the token reads its 32 nearest atoms and then its 16 nearest sites,

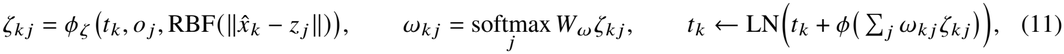

with *o* _*j*_ the embedding of the atom or site *j* at position *z* _*j*_ (*ω* has four heads). The offset model predicts an equivariant displacement built from unit vectors towards the atoms and from three vectors *e*_*k,c*_ that point from the site to the mean of its candidates within 1.2 Å, to the confidence-weighted mean of those within 0.8 Å and to its most confident candidate, capped at 1 Å; the rank model predicts a logit on top of the ranker’s own score 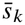, standardised within the structure:

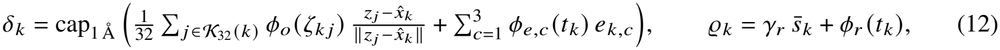

where cap_1_ (*δ*) = *δ* / max (1, ∥*δ*∥). Both heads start at zero, so that an untrained model returns the ranker’s sites in the ranker’s order. With *P* the sites within 1.0 Å of a water and *Q* those farther than 1.5 Å, the losses are

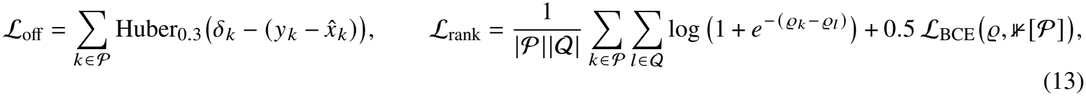

with *y*_*k*_ the water nearest to site *k*. The two models are trained separately: the offset model (five blocks of width 128) with *L*_off_ only, the rank model (four blocks of width 64, dropout 0.1, without the ranker embedding 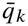) with *L*_rank_ only. At inference the sites are moved by the offset model, 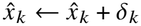, and then ordered by *ϱ*_*k*_; at most 1,500 sites are kept per structure.

### 4.4 Training

The generator was trained with AdamW (learning rate 2 × 10^−4^, weight decay 10^−4^, linear warm-up and cosine decay over a 50-epoch schedule) on one structure per step with gradient accumulation over eight, keeping an exponential moving average of the weights (decay 0.9995). Training was stopped after 41 epochs, and the epoch was chosen by the sum of *F*_1_ at parity within 1.0 and 0.5 Å of the generator’s own output, decoded as above, on the 800 scored validation structures: epoch 37, after 259,122 optimiser steps. The ranker was trained for 12 epochs (AdamW, one-cycle schedule, maximum learning rate 3 × 10^−4^) on the candidates of the 16,364 structures of the ranker part that have target waters, and its epoch was chosen on the monitored structures. The offset and rank models were trained for up to 20 epochs (AdamW, learning rate 3 × 10^−4^, weight decay 10^−4^ and 10^−2^) on the decoded sites of their training structures, keeping the epoch that scored best on the monitored structures. The final combination of the second stage was selected on the development list by a rule fixed before its results were known.

### 4.5 Evaluation

#### Matching and metrics

Predicted sites were matched one-to-one to crystallographic waters by minimum-cost assignment on Euclidean distance[37], with pairs beyond 2 Å forbidden. At a match radius *r* of 0.5 or 1.0 Å, coverage is the fraction of crystallographic waters matched within *r* and precision the fraction of predicted sites matched within *r*, computed per structure and averaged over structures. The curve of precision against coverage was traced by varying the threshold of each method, and the precision at a given coverage was obtained by linear interpolation along this curve. *F*_1_ at parity uses the *N* most confident sites at the lowest threshold of a method, *N* being the number of crystallographic waters of the structure; it is the point at which precision, recall and *F*_1_ coincide and does not depend on the choice of threshold. For every method, predicted sites farther than 5 Å from a solute heavy atom were removed before scoring, the rule by which the crystallographic waters were selected.

#### Uncertainty

Intervals are 95 % percentile intervals from resampling structures with replacement (2,000 resamples for means and differences, 300 for each point of a precision–coverage curve). Differences between methods were always computed on the same structures and resampled jointly; for recall in a class of waters, all waters of a resampled structure move together. Every model was trained once; because the generator draws a random set of candidates, the score of a single structure varies by about 0.01 between runs, and means over the test sets by much less.

#### Water classes and strata

For each crystallographic water we recorded its B-factor, its B-factor relative to the median B-factor of the protein atoms, the number of solute N and O atoms within 3.5 Å, the number of solute heavy atoms within 8 Å (burial), the number of other crystallographic waters within 3.5 Å and its distance to the nearest ligand atom, a ligand being a hetero group of at least eight heavy atoms that is not a buffer component, an ion or a modified amino acid. A water was found by a method when its parity read-out matched it within 1.0 Å.

#### Surface features and statistical potentials

On the development list, each of the six surface features was read at a point as the generator reads its surface context, by inverse-distance weighting over the eight nearest vertices, for crystallographic waters, for the *N* most confident sites and for 400 water-sized probes per structure placed 1.4 Å along the normal of random vertices. Explained variance of the within-structure confidence was measured on held-out structures. The statistical potential of a set of points along a feature is *w* = −*kT* ln(*ρ*/*ρ*_surface_), with *ρ* the share of the points in a bin of the feature, *ρ*_surface_ the share of the probes and *kT* at 298 K; thermal displacement is 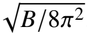.

#### Interface waters

In development structures with at least two protein chains of 20 or more residues, a water or a predicted site within 4 Å of heavy atoms of at least two chains belongs to the interface. Both groups of a structure were scored with the parity read-out restricted to the group, with as many predictions as the group has waters.

#### Binder case

From the development list we took the entries with exactly two protein chains of at least 30 residues that are different polymer entities sharing no UniProt accession, with a smaller chain (the binder) of 30 to 150 residues and a larger one (the target) of at least 120, a resolution of 2.0 Å or better, at least 50 crystallographic waters, at least 60 pairs of heavy atoms within 5 Å between the chains, a binder that buries at most 40 % of its own solvent-accessible surface in the complex, no ligand or third chain touching both, and one entry per pair of proteins; 10 complexes met these rules. Protein-only structures of the target alone and of the complex were written from the same file, their surfaces computed with the training pipeline, and MasifWater applied to both. Bridging waters have a protein N or O atom of each chain within 3.5 Å. The footprint is the target surface within 5 Å of a binder heavy atom; its density of predicted waters (the *N* most confident sites per 100 Å^2^ of surface) was compared with that of 200 random connected patches of the same number of vertices, and, to remove the effect of the footprint’s shape and chemistry, with the density that a linear fit over these patches predicts at the footprint’s own mean curvature and hydropathy. The null for bridging waters places, inside the same interface, as many water-sized probes as MasifWater placed sites there.

#### Unbound and bound structures

Each entry of the Protein–Protein Docking Benchmark 5.5[31, 32] names a complex and one unbound crystal structure for each partner; each partner in turn was taken as the target, which gives 514 cases. A case was kept if the complex and the unbound target were solved by X-ray diffraction at 2.5 Å or better; both crystals carry at least 0.27 modelled waters per residue; the complex has at least five bridging waters (a water with a protein N or O atom of the target and of the partner within 3.5 Å); neither entry is in the training or validation lists; the unbound and bound target are at least 90 % identical with at least 70 % of the interface residues present in the unbound structure; every input has 40 to 1,500 residues; and no ligand or further chain touches both sides. The rules were written down before any prediction was made and left 33 cases of 25 complexes (Supplementary Note 8). Protein-only structures of the unbound target, of the bound target without the partner and of the complex were passed through the pipeline of the training data and through MasifWater. For every input the read-out keeps the *K* most confident sites, with *K* equal to 0.57 times the number of residues of the input (the median number of crystallographic waters per residue of the development list), so that it depends on the water count of neither crystal. For the unbound input, the backbone atoms of the bound target’s residues within 10 Å of each bridging water were superposed on their counterparts in the unbound structure, and the predicted sites were compared with the water in this local frame; sites and waters were then matched one-to-one within 1.0 Å. The same fit carries each bridging water into the unbound crystal, where it counts as present if a crystallographic water, symmetry mates included, lies within 1.0 Å, and its position as free if no atom of a neighbouring molecule or of a hetero group lies within 4 Å. The null places, in the same interface, as many water-sized probes as MasifWater placed sites there. Intervals resample complexes, keeping both sides of a complex and repeated targets together.

### 4.6 Compared methods

All baselines were run in an earlier study with the same test sets and scoring, and their outputs were re-scored here unchanged. WaterFlow[24] (github.com/prism-science/WaterFlow, commit 8fe20d9) was run with the released weights of both models, with and without crystal symmetry mates, its own inference code and ESM3 embeddings, on the deposited mmCIF file of each entry (fair set) or the PDB-REDO mmCIF file (hold-out); its own clustering at 1.52 Å was used at twelve confidence thresholds. SuperWater[22] was run with its released score and confidence models, 15 candidates per residue, 20 reverse steps and its own decoding, on the structure files of its data set (fair set) or files built in the same way (hold-out), with ESM-2 embeddings[23]. GalaxyWater-CNN[18] (github.com/seoklab/GalaxyWater-CNN, commit 75f8310) was run with both released networks, called once per structure with a low score cut-off to avoid a displacement of the sites written by the released script at its higher default cut-offs, and twelve cut-offs between 26 and 50 were applied to the scores of its sites. HydraProt[19] (github.com/azamanos/HydraProt, commit 20fa6c0) was run with its default parameters and a fixed random seed, varying the final confidence cut-off. Every method received the polypeptide and all hetero groups of the asymmetric unit.

### 4.7 Implementation

The model is implemented in PyTorch. Training and inference used two servers, one with four NVIDIA A100 GPUs (40 GB each) and one with two NVIDIA RTX PRO 6000 Blackwell GPUs (96 GB each). Every model was trained on a single GPU: the generator (about three hours per epoch) and the two site models on an A100, the ranker on an RTX PRO 6000; the predictions for the test sets were computed on the A100 server, and the compared methods were run on the RTX PRO 6000 server. Surfaces were computed on the CPUs of a cluster (about 80 to 150 s per structure). The timings quoted in Results were measured on 40 structures of the hold-out on one otherwise idle A100 for generation, scoring and decoding, and on one CPU thread for the two site models; the five methods are compared on one RTX PRO 6000 in Supplementary Note 4.

## Supporting information

Supplemental Tables and Figures, and will be used for the link to the file on the preprint site.

## Data and code availability

Training code, the trained weights of all four networks and the scripts that reproduce every figure and table are available at https://github.com/AIB001/masif-water-drifting. The structures are from the Protein Data Bank[38] and PDB-REDO[33]; the lists that define the training, validation, development and test sets, and the predictions of MasifWater on both test sets, are provided with the code.

## Author information

**Author contributions**. Zhaoqi Shi and Xiandi Jiang contributed equally to this work.

