## Supplemental Tables and Figures, and will be used for the link to the file on the preprint site. for "A surface-conditioned drifting model for predicting ordered water in protein structures"


### Contents


| | | |
|---|---|---|
| **1** | **Data** | **1** |
| **2** | **Development of the generator and of the second stage** | **2** |
| **3** | **Architecture and settings** | **3** |
| **4** | **Run time** | **4** |
| **5** | **Further comparisons with the other methods** | **5** |
| **6** | **What the confidence encodes** | **9** |
| **7** | **Waters between protein chains** | **9** |
| **8** | **Interface water before the partner arrives** | **9** |


### Supplementary Note 1 Data

The lists below were fixed in this order, each by a rule written down before its single random draw (seed 42), and none was shaped by a test set. The development list and the validation set have different purposes: the validation set is scored after every epoch of the generator and selects its epoch; the development list was used for every decision to adopt a model or a change, and was never used for training or for selecting an epoch.

**Table S1: Data lists.** PDB-REDO entries: re-refinements of X-ray entries with a resolution of 2.5 Å or better, released up to 22 April 2026 (training, validation), or between 7 January and 10 June 2026 (development). Monitored: the structures on which the epochs of the ranker and of the two site models were selected. Of the 16,368 structures of the ranker part, 4 have no crystallographic water that passes the target rule (B-factor below 40 $Å^2$) and give no training candidates, so the ranker is trained on 16,364.

| List | Composition | Structures | Use |
| --- | --- | ---: | --- |
| Training | SuperWater training part, 2,133 complexes, PDB-REDO entries | 54,559 | generator |
| ranker part | random 30 % of the training set | 16,368 | ranker (16,364 have target waters) |
| monitored | random, outside the ranker part | 1,024 | epoch selection, second stage |
| offset model | training set without the monitored structures | 53,535 | offset model |
| rank model | offset list without the ranker part | 37,167 | rank model |
| Validation | SuperWater validation part, random PDB-REDO entries | 5,892 | epoch of the generator (first 800) |
| Development | WaterFlow validation entries not in our lists; 2026 entries | 1,942 | every design decision |
| Fair set (test) | SuperWater test structures outside all training data | 205 | comparison |
| Temporal hold-out (test) | complexes released from 17 June 2026 | 1,127 | comparison |

Crystallographic waters per residue differ strongly between the sources: the SuperWater data set was selected for more than 0.6 waters per residue, whereas the PDB-REDO entries and especially the 2026 entries span much sparser structures. The development list was therefore built to contain all of the early-2026 entries, and every result by water density is reported at the quartiles of the development list (0.27, 0.57 and 0.87 waters per residue) rather than at those of a test set.

Sequence identity of the test sets to the training data (Methods): median identity to the training set of MasifWater is 100 % for the fair set and 98 % for the hold-out (WaterFlow: 100 % and 90 %). Below 30 % identity lie 4 structures of the fair set and 120 of the hold-out for MasifWater, and 16 and 125 for WaterFlow.

### Supplementary Note 2 Development of the generator and of the second stage

All results in this note were obtained on validation or development structures and guided the design; none uses a test set. Where a comparison involves the first, smaller division of the data (SuperWater training part and the 2,133 complexes, 15,787 structures), it is marked so.

**Drifting against flow matching.** A drifting generator and a flow-matching generator with identical encoders, refinement network, seeds and data (the first division) were compared at the same epochs on 300 validation structures, each decoded at local peaks of its own confidence. After 25 epochs, $F_1$ at parity was 0.444 / 0.272 (1.0 / 0.5 Å) for drifting with one step and 0.406 / 0.280 for flow matching with ten integration steps, a paired difference of +0.037 [+0.033, +0.042] and −0.007 [−0.011, −0.003]. With an oracle confidence (the distance of each candidate to the nearest water), the candidates of the drifting generator would reach 0.90 / 0.70, those of flow matching 0.78 / 0.51. The candidate clouds differ in shape: around each water the drifting cloud is a broader ball whose density at the centre is 156 points per $Å^3$, against 367 for flow matching. A decoding rule that clusters candidates by single linkage at 0.7 Å merges neighbouring waters of such a cloud into one site; decoding at local peaks of the confidence, with sites at the confidence-weighted mean of the candidates within 1.5 Å, raised $F_1$ of the same early drifting cloud from 0.302 / 0.136 to 0.394 / 0.214, whereas flow matching was insensitive to the rule. The epoch of a generator must therefore be chosen with the decoding rule of the pipeline: a score based on single linkage reversed the sign of the difference between two drifting generators of different depth (−0.088 instead of +0.026 / +0.041).

**Length scales of the field.** Starting from $\tau$ = 0.3, 0.7 and 1.5 Å, adding 0.1 Å raised $F_1$ by +0.011 / +0.019 (1.0 / 0.5 Å) and adding 0.2 Å by a further +0.014 / +0.018; a scale of 0.05 Å did not help, and a long scale of 3.0 Å, a narrow noise prior and unnormalised fields all reduced the validation score.

**Depth and data.** On the final division, a generator with six surface layers, five atom layers and three refinement rounds reached 0.549 / 0.433 at its best epoch on the 800 validation structures, against 0.518 / 0.386 for four, three and two (paired +0.031 [+0.028, +0.033] / +0.047 [+0.045, +0.050]); it was ahead at every epoch. Trained on the final division rather than the first, a generator of the standard depth was +0.032 [+0.029, +0.035] / +0.040 [+0.036, +0.043] better on the same 800 structures, none of which either generator had seen.

**Ranker and second stage.** Changes to the training objective of the point-wise ranker (alternative winner labels, local-shell features, ranking losses, all waters as targets, a separate ranking head, the context of known waters) moved $F_1$ on the development list by at most 0.003 or reduced it. A second stage acting on the decoded sites was the first change that helped: trained on the first division, the offset model added +0.003 / +0.023 and the rank model +0.015 / +0.008 (both +0.018 / +0.033); trained on the final division, the second stage added a further +0.011 / +0.016. The rank model overfits when it is trained on structures the ranker has seen, which is why it is trained only on the others. Altogether the final pipeline is +0.030 [+0.029, +0.032] / +0.044 [+0.042, +0.046] better on the development list than the pipeline adopted before the final division, and reaches 0.560 / 0.466 there.

**The second stage on the test sets.** The effect of the two site models on the test sets is given in Supplementary Table S2.

**Table S2: Contributions of the second stage on the test sets.** $F_1$ at parity of the decoded sites in the order of the ranker, and the paired gains (95 % bootstrap intervals) from re-ordering them with the rank model and from moving them with the offset model.

| Read-out | $F_1$, 1.0 Å | $F_1$, 0.5 Å |
| --- | --- | --- |
| *Fair set (205 structures)* | | |
| Ranker alone (decoded sites in the ranker’s order) | 0.615 | 0.465 |
| + rank model | +0.0171 [+0.0148, +0.0195] | +0.0105 [+0.0090, +0.0120] |
| + rank model + offset model (MasifWater) | +0.0229 [+0.0202, +0.0257] | +0.0432 [+0.0387, +0.0478] |
| + offset model alone | +0.0052 [+0.0041, +0.0063] | +0.0313 [+0.0277, +0.0350] |
| MasifWater | 0.638 | 0.508 |
| *Temporal hold-out (1,126 structures)* | | |
| Ranker alone (decoded sites in the ranker’s order) | 0.546 | 0.437 |
| + rank model | +0.0156 [+0.0141, +0.0170] | +0.0094 [+0.0083, +0.0106] |
| + rank model + offset model (MasifWater) | +0.0184 [+0.0169, +0.0198] | +0.0270 [+0.0253, +0.0287] |
| + offset model alone | +0.0025 [+0.0021, +0.0029] | +0.0168 [+0.0157, +0.0181] |
| MasifWater | 0.564 | 0.464 |

### Supplementary Note 3 Architecture and settings

Supplementary Table S3 lists the components of MasifWater with their sizes and the settings of training and inference; the equations that define them are given in Methods (Section 4.3 of the main text).

**Table S3: Architecture and settings of MasifWater.**

| | |
| --- | --- |
| Surface | all components of the solvent-excluded surface (internal cavities included); six MaSIF features and an internal-component flag per vertex; 16 geodesic neighbours within 8 Å |
| Atoms | every solute heavy atom; 26 residue-free features |
| Surface encoder | graph transformer, 6 layers, width 256, 4 heads, dropout 0.15; geodesic pooling at 2.0 and 4.5 Å |
| Atom encoder | 5 E($n$)-equivariant layers, width 128, 4.5 Å radius graph |
| Seeds | surface normals (1.6–4.0 Å) and polar atoms (2.5/2.8/3.1 Å, 16 per atom; polar-pair midpoints); one per 0.7 Å cell; at most 8,000 |
| Generator | one pass of an equivariant refinement network, 3 rounds of width 256; noise widths 0.5–4.0 Å (six at inference); 48,000 candidates per structure |
| Drifting field | attraction to the waters, repulsion among candidates; kernel $\exp(-d/\tau)$, $\tau$ = 0.1, 0.2, 0.3, 0.7, 1.5 Å, each normalised to unit RMS; loss weights: drift 1.0, confidence 0.1, vertex saliency 0.2 |
| Generator training | 54,559 structures; AdamW, learning rate $2 \times 10^{-4}$, weight decay $10^{-4}$, 50-epoch cosine schedule, stopped after 41 epochs; gradient accumulation 8; EMA 0.9995; at most 3,000 seeds per step; epoch 37 selected on 800 validation structures |
| Ranker | 3 invariant message-passing layers of width 128 on 16 nearest candidates; read-outs of 32 vertices and 24 atoms; 16 distance bins and a winner logit; 12 epochs on the 16,364 structures of the ranker part that have target waters |
| Decoding | local peaks of the confidence; site at the weighted mean within 1.5 Å; suppression within 2.2 Å |
| Offset model | 5 blocks of width 128; 32 atoms and 16 sites per site; displacement $\leq$ 1.0 Å; 53,535 structures |
| Rank model | 4 blocks of width 64, dropout 0.1, weight decay $10^{-2}$; pairwise ranking loss; 37,167 structures |
| Parameters | generator 6.8 M, ranker 0.34 M, offset model 1.6 M, rank model 0.35 M |
| Run time | 4.7 s per structure on one A100 (generation, ranking, decoding) and 1.3 s on one CPU thread (site models), without the computation of the surface; comparison of the methods in Supplementary Note 4 |
| Hardware | four NVIDIA A100 (40 GB) and two NVIDIA RTX PRO 6000 Blackwell (96 GB) GPUs; one GPU per training (generator and site models on an A100, ranker on an RTX PRO 6000); surfaces on the CPUs of a cluster |

### Supplementary Note 4 Run time

The five methods were timed on the same 30 structures of the temporal hold-out (116 to 1219 residues; ten from each third of the residue counts, drawn with a fixed seed among the structures that every method predicted), one structure at a time, with the settings of the benchmark, on one NVIDIA RTX PRO 6000 Blackwell GPU (96 GB) of a server with two Intel Xeon Gold 6542Y processors. Each time is the faster of two runs and excludes the start of the process and the loading of the weights. *Preparation* is the work a method does on a new structure before its network runs, as far as its code separates it (language-model embeddings and graphs for WaterFlow and SuperWater; reading the surface and computing the geodesic neighbours for MasifWater); *prediction* is the network and the method's own decoding to sites. The predictions of the timed runs were checked against the stored predictions of the benchmark. The server is shared: the load of other jobs on the card varied between 2 and 99 % utilisation from run to run. Taking the faster of two runs reduces this effect without removing it, so that the comparison between methods is indicative.

**Table S4: Run time on one RTX PRO 6000 Blackwell GPU.** 30 structures of the temporal hold-out, one at a time. Thirds: median total time for the ten smallest, the ten middle and the ten largest structures. Exponent: slope of the total time against the number of residues on logarithmic axes. GW-CNN, GalaxyWater-CNN. For MasifWater the molecular surface is computed beforehand on CPUs and is not included (see text).

| | Seconds per structure, median | | | Small / medium / large | Exponent | GPU memory |
|---|---|---|---|---|---|---|
| Method | preparation | prediction | total [quartiles] | third (s) | of size | (GB) |
| HydraProt | 0.0 | 1.8 | 1.8 [1.1, 4.2] | 1.0 / 1.8 / 5.4 | 0.94 | 5 |
| MasifWater | 1.5 | 2.5 | 3.9 [3.4, 6.5] | 3.3 / 3.9 / 8.3 | 0.54 | 13 |
| WaterFlow | 1.2 | 3.5 | 4.8 [2.3, 10.5] | 1.7 / 4.8 / 14.0 | 1.13 | 12 |
| SuperWater | 0.4 | 5.5 | 5.8 [2.0, 15.6] | 1.5 / 5.8 / 20.9 | 1.42 | 20 |
| GW-CNN (compound) | 0.0 | 7.6 | 7.6 [4.5, 16.1] | 4.0 / 7.6 / 18.9 | 0.88 | 1 |
| GW-CNN (protein) | 0.0 | 12.3 | 12.3 [6.9, 18.6] | 6.4 / 12.3 / 21.8 | 0.70 | 1 |

HydraProt is the fastest method (1.8 s per structure), followed by MasifWater (3.9 s, of which 2.5 s for the prediction), WaterFlow (4.8 s), SuperWater (5.8 s) and the two networks of GalaxyWater-CNN (7.6 and 12.3 s). The time of MasifWater depends least on the size of the structure: because the number of candidates is capped, it grows with the 0.54 power of the number of residues, against 1.13 for WaterFlow and 1.42 for SuperWater, whose samplers integrate a trajectory for a number of points proportional to the size (Supplementary Fig. S1). For the largest third of the structures MasifWater needs 8.3 s, WaterFlow 14.0 s and SuperWater 20.9 s. The molecular surface that MasifWater reads is computed beforehand by the MaSIF pipeline on a CPU (median 66 s for these structures, measured on the cluster that prepared the data) and is not part of these times.

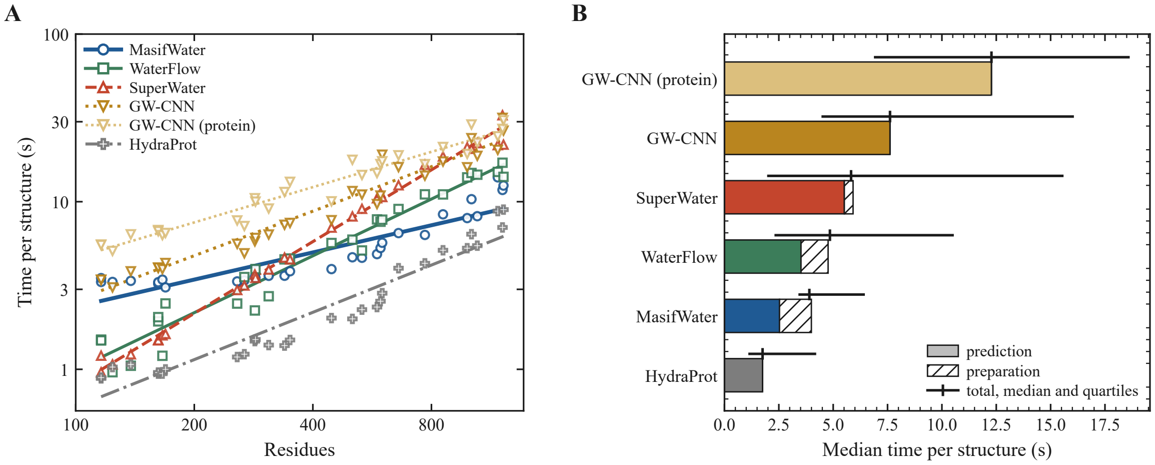



**Figure S1: Run time of the five methods** (GW-CNN, the two networks of GalaxyWater-CNN). **A**, Time per structure (preparation and prediction) against the number of residues; lines, power-law fits. **B**, Median time per structure, divided into prediction (filled) and preparation (hatched); bar, median and quartiles of the total. 30 structures of the temporal hold-out on one NVIDIA RTX PRO 6000 Blackwell GPU; the surface computation of MasifWater is not included.

### Supplementary Note 5 Further comparisons with the other methods

The figures of this note describe the predictions of the main benchmark in more detail. They use the stored predictions and the scoring of the main text; no model was run again and nothing was selected on the test sets.

**Every method, structure by structure.** MasifWater has the higher $F_1$ within 1.0 Å on 99, 98 and 100 % of the structures of the fair set against SuperWater, GalaxyWater-CNN and HydraProt, and on 91 % against WaterFlow (97 % within 0.5 Å); on the temporal hold-out the shares are 98, 94, 98 and 62 % (Supplementary Fig. S2).

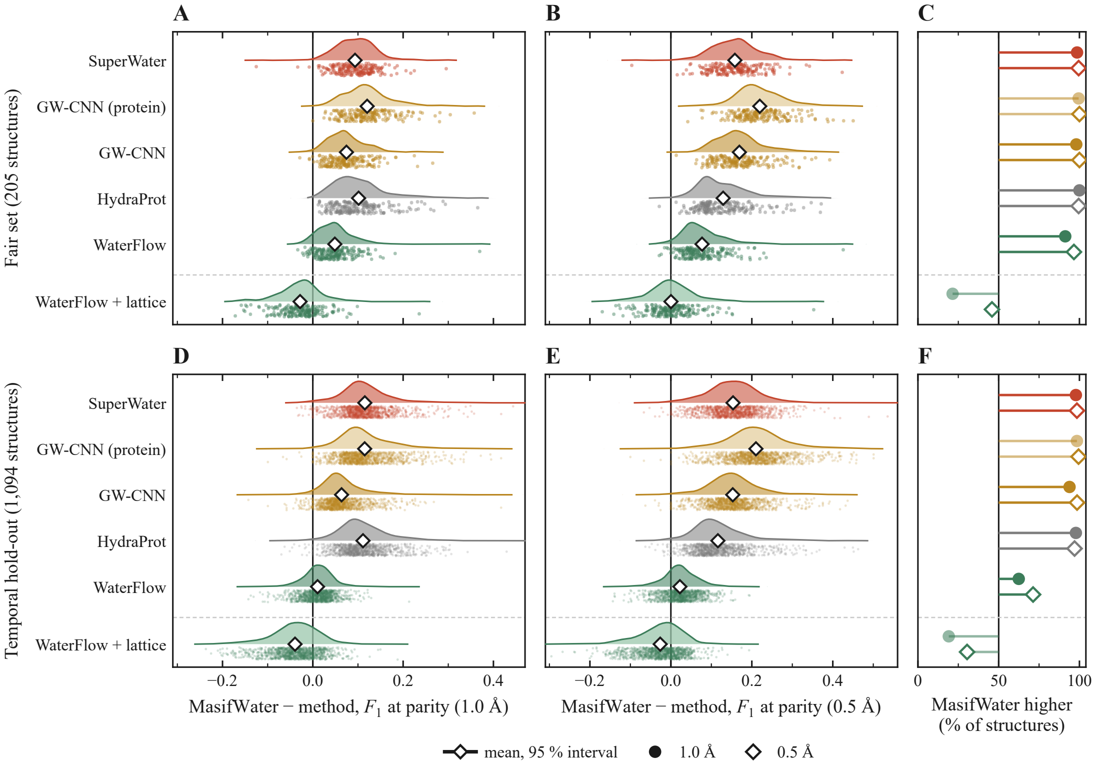



**Figure S2: Per-structure comparison with every method.** Difference in $F_1$ at parity between MasifWater and each other method on the same structures. **A**,**B**, Fair set (205 structures), match radius 1.0 and 0.5 Å: distribution over the structures (density above the line, one point per structure below it) and mean with its 95 % bootstrap interval (diamond). **C**, Share of the structures on which MasifWater has the higher $F_1$ (filled, 1.0 Å; open, 0.5 Å). **D**–**F**, The same on the temporal hold-out (1,094 structures). GW-CNN, compound network of GalaxyWater-CNN; GW-CNN (protein), its protein network. Below the dashed line, WaterFlow given the crystal lattice, an input that no other method in the figure receives.

**Match radius and position error.** The sites of each method were matched once to the crystallographic waters, and the radius within which a matched pair counts was then varied between 0.25 and 2.0 Å (Supplementary Fig. S3). The lead of MasifWater over WaterFlow is positive at every radius and largest at small ones: +0.080 at 0.45 Å on the fair set and +0.027 at 0.30 Å on the hold-out, against +0.032 [+0.028, +0.036] and +0.006 [+0.004, +0.008] at 2.0 Å. It therefore consists of better placement and of better choice of sites. Among the pairs matched within 1.0 Å, the sites of MasifWater lie closest to their waters: the median distance is 0.28 Å on the fair set and 0.28 Å on the hold-out, against 0.32 and 0.30 Å for WaterFlow, 0.35 and 0.33 for HydraProt, 0.40 and 0.39 for SuperWater and 0.44 and 0.44 for GalaxyWater-CNN, and 79 and 80 % of these pairs are within 0.5 Å. At the smallest radius, 0.25 Å, MasifWater is ahead even of WaterFlow with the crystal lattice on the fair set (+0.026 [+0.019, +0.033]) and level with it on the hold-out (−0.001 [−0.004, +0.002]).

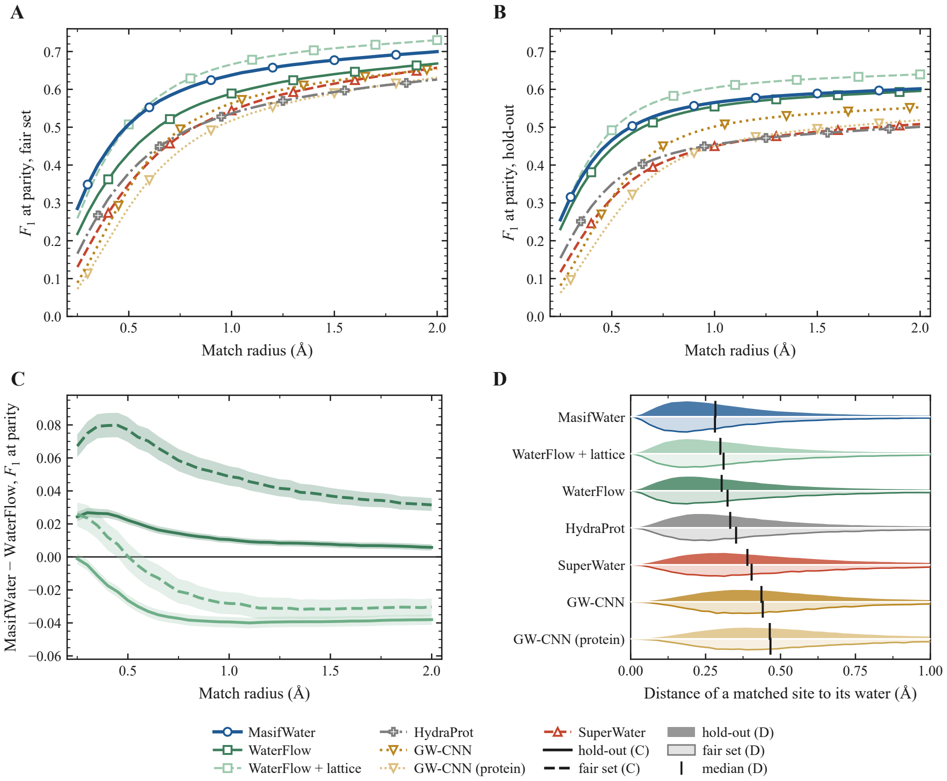



**Figure S3: Accuracy against the match radius, and the position error of matched sites.** Each method's sites are matched to the crystallographic waters once (one-to-one, pairs beyond 2 Å forbidden, the $N$ most confident sites); the radius decides which matched pairs count. **A**,**B**, $F_1$ at parity against the match radius on the fair set and on the temporal hold-out. **C**, MasifWater − WaterFlow against the radius, without (dark) and with (light) the crystal lattice as input to WaterFlow; solid, hold-out; dashed, fair set; bands, 95 % bootstrap intervals over structures. **D**, Distance between a matched site and its water for the pairs within 1.0 Å (hold-out above the line, fair set below; bar, median), ordered by the hold-out median.

**Resolution, water density and sequence identity.** Main Table 2 gives the strata of the hold-out for WaterFlow; Supplementary Fig. S4 gives them for every method. Against SuperWater, GalaxyWater-CNN and HydraProt the lead of MasifWater holds in each of the 13 strata, by at least +0.045 within 1.0 Å and +0.100 within 0.5 Å. It is largest where water is sparse: in structures with fewer than 0.27 crystallographic waters per residue SuperWater and HydraProt reach 0.275 and 0.289, against 0.427 for MasifWater. The $F_1$ of no method changes by more than 0.03 between the lowest and the highest class of sequence identity.

**Water classes on both test sets.** Main Table 3 lists recall by water class on the hold-out; Supplementary Fig. S5 adds the fair set. MasifWater has the highest recall of the five methods in all 21 classes on the fair set and in 20 of them on the hold-out. The methods differ most for the waters without a polar partner on the solute, of which MasifWater finds 0.364 on the fair set and 0.261 on the hold-out, SuperWater 0.235 and 0.156, and HydraProt 0.139 and 0.083. The profile of the lead over WaterFlow is the same on both sets, largest for these waters (+0.082 [+0.072, +0.091] and +0.033 [+0.029, +0.037]); for waters within 5 Å of a ligand, MasifWater is ahead on the fair set (0.730 against 0.680; +0.051 [+0.031, +0.070]) and level on the hold-out.

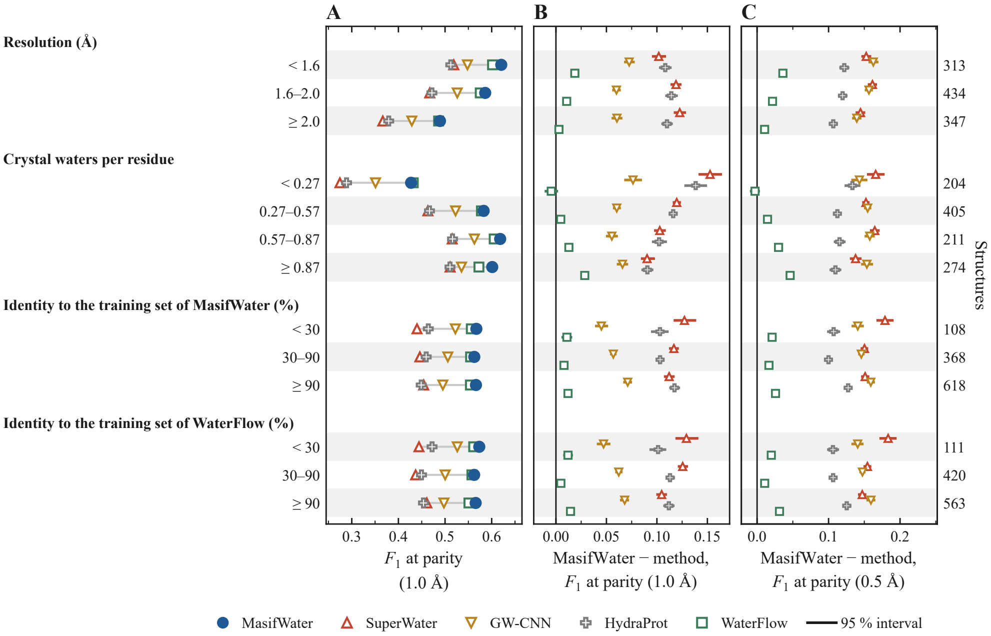



**Figure S4: Temporal hold-out by resolution, water density and sequence identity, for every method.** The 1,094 structures divided by resolution, by crystallographic waters per residue (cut at the quartiles of the development list) and by the highest sequence identity of a chain to the training data of MasifWater and of WaterFlow (number of structures at the right). **A**, $F_1$ at parity within 1.0 Å of the five methods. **B**,**C**, MasifWater − method within 1.0 and 0.5 Å, mean over the structures of the stratum with its 95 % bootstrap interval. GW-CNN, compound network of GalaxyWater-CNN.

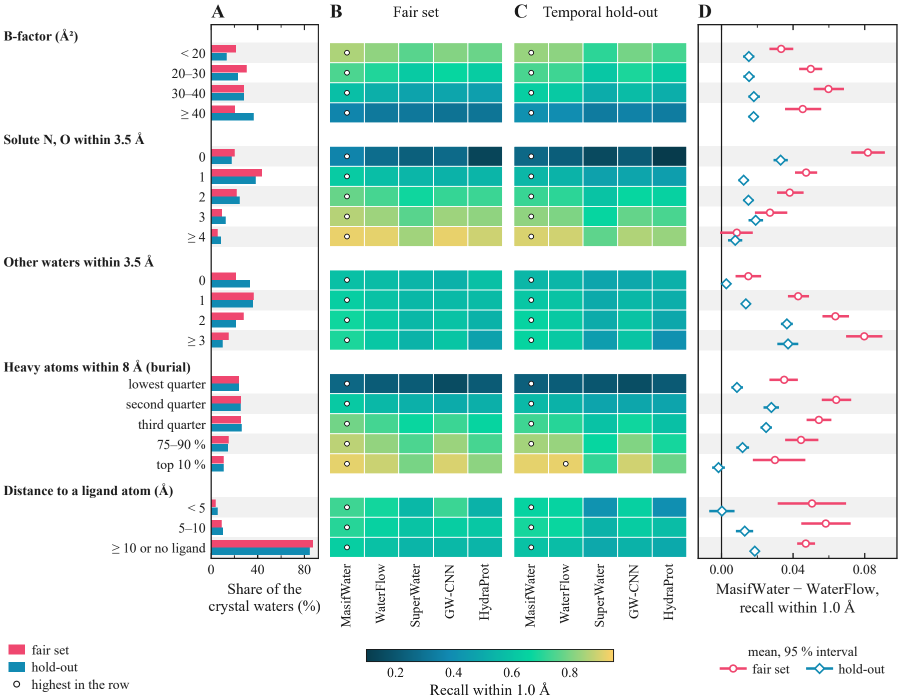



**Figure S5: Which waters are found, for every method on both test sets.** Crystallographic waters grouped by B-factor, by the number of solute N and O atoms within 3.5 Å, by the number of other crystallographic waters within 3.5 Å, by burial (solute heavy atoms within 8 Å; quarters of the waters of each set, the most buried quarter divided at 90 %) and by distance to the nearest ligand atom. **A**, Share of the waters of each set in the class. **B**,**C**, Fraction of the waters of a class matched within 1.0 Å by the parity read-out of each method; circle, highest value of the row. **D**, MasifWater − WaterFlow with a 95 % bootstrap interval over structures. GW-CNN, compound network of GalaxyWater-CNN.

### Supplementary Note 6 What the confidence encodes

The confidence of a site was regressed on the surface features read at the site, z-scored within each structure, and the variance explained was measured on held-out structures (Supplementary Table S5). Curvature carries most of what the surface tells the confidence; the hydrogen-bond potential adds a smaller, independent part; electrostatics and hydropathy add almost nothing. The number of solute atoms around a site, which the model reads through its atom stream, explains about as much as the six surface features together, and the two combined explain about half of the variance. In the top decile of confidence, 0.71 of the sites match a crystallographic water within 1.0 Å, against 0.011 in the lowest decile.

The shares of waters found are means over the 1,942 structures, as $F_1$ is, and the thirds of mean curvature are cut on the curvature in $Å^{-1}$ over all waters, as in Fig. 3B,H. Of the crystallographic waters of a structure, 56 % on average are found by the parity read-out, 24 % have a site within 1.0 Å that is ranked below the first $N$, and 20 % have none (pooled over all 535,376 waters, 61 % are found, because water-rich structures are predicted better). In the most concave third of the surface the three shares are 83, 12 and 5 % (88 % found when pooled), in the middle third 56, 30 and 14 %, and in the most convex third 23, 36 and 41 %. At equal confidence, sites on convex regions of the surface are as often correct as sites in grooves, so that the lower recall there reflects information that the solute does not carry, not a bias of the ranking.

**Table S5: What explains the confidence** (development list, 1,942 structures, 2,200,597 sites). Held-out $R^2$ of the within-structure confidence.

| Predictors of the confidence | Held-out $R^2$ |
| --- | --- |
| Mean curvature | 0.36 |
| Shape index | 0.36 |
| Hydrogen-bond potential (magnitude) | 0.06 |
| Hydropathy | 0.006 |
| Electrostatics (magnitude) | 0.005 |
| Gaussian curvature | 0.001 |
| All six features, linear | 0.44 |
| All six features, gradient boosting | 0.48 |
| Solute contacts (N, O within 3.5 Å; heavy atoms within 8 Å) | 0.45 |
| All six features and contacts | 0.52 |

### Supplementary Note 7 Waters between protein chains

The interface group of main Results was defined with a radius of 4 Å; Supplementary Table S6 shows that the result does not depend on this choice: at 4, 5 and 6 Å the waters between two chains are predicted better than the other waters of the same structures. The single-chain structures of the list are given for reference.

**Table S6: Waters between protein chains** (development list). $F_1$ at parity (1.0 / 0.5 Å) of the interface group (waters and sites within the given radius of heavy atoms of at least two chains), of the other waters of the same 1,044 multi-chain structures, and of the 898 single-chain structures.

| Interface radius | Interface waters | Other waters (same structures) | Single-chain structures |
| --- | --- | --- | --- |
| 4 Å | 0.568 / 0.466 | 0.520 / 0.431 | 0.589 / 0.495 |
| 5 Å | 0.559 / 0.448 | 0.522 / 0.434 | 0.589 / 0.495 |
| 6 Å | 0.555 / 0.443 | 0.521 / 0.435 | 0.589 / 0.495 |

### Supplementary Note 8 Interface water before the partner arrives

#### Binder–target complexes of the development list

**Set.** The rules (Methods) were fixed before the predictions were made. A first set chosen by chain size alone contained mostly interfaces that are not a binder on a target: subunits of single proteins cut in two that fold

**Table S7: The ten binder–target complexes.** Residues: target / binder. Bridging waters: crystallographic waters with a protein N or O of each chain within 3.5 Å (crystal), and how many of them have a predicted site within 1.0 Å when MasifWater is given the target alone or the complex. Footprint: predicted waters per 100 Å$^2$ of target surface within 5 Å of the binder, and the density that a random patch of the same size, mean curvature and hydropathy is expected to hold.

| | | | | Res. | Bridging waters | | | Footprint | |
| --- | --- | --- | --- | --- | --- | --- | --- | --- | --- |
| PDB | Target | Binder | Residues | (Å) | crystal | target alone | complex | predicted | expected |
| 28WF | 2'-O-methyltransferase nsp16 | Non-structural protein 10 | 297 / 113 | 1.70 | 11 | 5 | 8 | 1.61 | 1.93 |
| 4EUK | Histidine-containing phosphotransfer protein 1 | Histidine kinase 5 | 152 / 136 | 1.95 | 3 | 0 | 3 | 0.81 | 1.33 |
| 4Q57 | Plectin | Calmodulin | 244 / 65 | 1.80 | 4 | 1 | 4 | 1.60 | 1.72 |
| 4RLJ | (3R)-hydroxyacyl-ACP dehydratase subunit HadB | (3R)-hydroxyacyl-ACP dehydratase subunit HadA | 147 / 144 | 1.75 | 14 | 4 | 14 | 1.04 | 1.16 |
| 6I1S | Activin receptor type-1 | Peptidyl-prolyl cis-trans isomerase FKBP1A | 322 / 109 | 1.52 | 9 | 1 | 6 | 0.37 | 0.76 |
| 8S2M | Immunity Protein TriX | Complete genome segment 11/17 | 132 / 128 | 1.28 | 17 | 5 | 16 | 2.33 | 2.26 |
| 9QUG | (E3-independent) E2 ubiquitin-conjugating enzyme | Polyubiquitin-B | 283 / 76 | 1.75 | 9 | 3 | 8 | 1.18 | 1.08 |
| 9TP9 | Scaffold protein ILK | Alpha-parvin | 269 / 123 | 1.45 | 3 | 0 | 3 | 0.29 | 1.69 |
| 9YGS | Isoform 2B of GTPase KRas | RAF proto-oncogene serine/threonine-protein kinase | 168 / 77 | 1.68 | 5 | 1 | 4 | 1.10 | 1.48 |
| 9Z5W | GTPase HRas | N-LHY affibody | 150 / 56 | 1.80 | 3 | 0 | 3 | 0.75 | 0.73 |

together, prodomains of proteases, intertwined cofactors and homodimers. It was replaced by the rules given here, which require two different proteins and a binder that does not wrap around its target. One of the ten complexes (the E2–ubiquitin pair) turned out, after the rules had been applied, to be a covalent conjugate; it was kept, and removing it changes no conclusion.

**Robustness.** The read-out keeps the $N$ most confident sites, $N$ being the number of crystallographic waters, which a designer does not know and which, for the target alone, counts the bridging waters being scored. With $N$ halved, the target-alone prediction still places 11.3 % of the bridging waters against 1.8 % for the random null (paired +0.095); with $N$ doubled, 57.4 % against 10.3 % (+0.471). The footprint holds fewer predicted waters than random patches at every read-out length (−0.39 [−0.60, −0.20] and −0.66 [−1.12, −0.32] per 100 Å$^2$ for halved and doubled $N$), but once its convexity and hydropathy are accounted for the remaining deficit (−0.30 [−0.61, −0.08] at the standard read-out) is not significant at halved or doubled $N$ (−0.08 [−0.18, +0.03] and −0.25 [−0.65, +0.04]). The hydration map thus marks the binding site mainly through its geometry and chemistry. The same bridging recovery is obtained when a water counts as placed under one-to-one assignment instead of by its nearest site, and every target-alone prediction was verified to have used only the atoms of the isolated chain.

The footprint of the binder holds fewer predicted waters than random patches of the target (1.11 against 1.83 per 100 Å$^2$; paired −0.72 [−1.10, −0.39]), and the binder displaces only 3.0 % of the predicted hydration shell of the target.

### Unbound and bound structures from the Docking Benchmark

**Selection.** The rules of Methods were written into the selection script before any prediction was run on these structures, and they use only the deposited coordinates and the records of the Protein Data Bank. Supplementary

**Table S8: Selection of the unbound–bound cases.** Cases and complexes that remain after each rule, in the order in which the rules were applied.

| Rule | Cases | Complexes |
|---|---|---|
| all cases of Benchmark 5.5 (each partner of each entry as the target) | 514 | 257 |
| complex and unbound target solved by X-ray diffraction at 2.5 Å or better | 242 | 144 |
| all chains in the deposited asymmetric unit | 233 | 137 |
| at least 0.27 modelled waters per residue in both crystals | 156 | 95 |
| at least five bridging waters in the complex | 119 | 72 |
| neither entry in the training or validation lists | 45 | 34 |
| unbound and bound target at least 90 % identical, 70 % of the interface residues present | 44 | 33 |
| 40 to 1,500 residues in every input | 44 | 33 |
| no ligand and no further chain in contact with both sides | 33 | 25 |

**Table S9: Bridging waters placed from the three inputs, by read-out length and match radius.** Pooled over the 378 bridging waters; differences in percentage points with 95 % bootstrap intervals over complexes.

| | | Bridging waters placed (%) | | | | |
|---|---|---|---|---|---|---|
| Sites per residue | Radius (Å) | unbound | partner deleted | complex | partner deleted − unbound | complex − partner deleted |
| 0.27 | 0.5 | 3.7 | 9.0 | 44.2 | +5.3 [+3.4, +7.4] | +35.2 [+28.2, +43.3] |
| 0.27 | 1.0 | 8.2 | 13.5 | 59.0 | +5.3 [+2.6, +7.8] | +45.5 [+37.4, +53.4] |
| 0.27 | 1.5 | 10.6 | 15.9 | 61.1 | +5.3 [+2.2, +8.4] | +45.2 [+36.9, +53.4] |
| 0.57 | 0.5 | 7.1 | 14.0 | 55.8 | +6.9 [+4.3, +9.6] | +41.8 [+34.9, +49.4] |
| 0.57 | 1.0 | 17.2 | 25.7 | 78.3 | +8.5 [+4.6, +12.3] | +52.6 [+46.9, +58.9] |
| 0.57 | 1.5 | 21.2 | 31.0 | 84.4 | +9.8 [+4.8, +14.8] | +53.4 [+47.5, +59.1] |
| 0.87 | 0.5 | 8.5 | 18.0 | 57.7 | +9.5 [+6.5, +12.7] | +39.7 [+32.4, +47.4] |
| 0.87 | 1.0 | 22.8 | 34.4 | 83.9 | +11.6 [+7.2, +16.0] | +49.5 [+42.9, +56.2] |
| 0.87 | 1.5 | 29.4 | 42.6 | 91.0 | +13.2 [+9.0, +17.4] | +48.4 [+43.1, +54.0] |

Table S8 gives the number of cases after each rule and Supplementary Table S10 the 33 cases. Requiring that neither the complex nor the unbound structure is in the training or validation lists removed most candidates (119 cases before this rule, 45 after it). The median resolution is 2.03 Å for the complexes and 2.00 Å for the unbound structures. The 378 bridging waters are counted per case; 297 are distinct, because both partners of a complex can be targets.

**Read-out and radius.** The ordering of the three inputs and both differences hold for every combination of the read-out length (0.27, 0.57 and 0.87 sites per residue, the quartiles of the water content of the development list) and of the match radius (Supplementary Table S9): the lower bound of the interval of the conformational term is at least +2.2 percentage points and that of the partner term at least +28.2.

**Waters present in the unbound crystal.** A bridging water counts as present in the unbound crystal if a crystallographic water of that crystal, symmetry mates included, lies within 1.0 Å after the local fit: 64 of 378 (16.9 % [11.7, 22.3]; 84 within 1.5 Å). In the unbound crystal, 106 of the 378 positions lie within 4 Å of a neighbouring molecule, so that a water seen there may be held by a crystal contact. The comparison of the main text therefore uses the 255 positions that are free in the unbound crystal: 46 with a water, of which MasifWater places 60.9 % [45.6, 76.4] from the unbound structure, 67.4 % without the partner and 91.3 % from the complex, and 209 without, of which it places 10.0 % [5.8, 14.8], 23.0 % and 78.9 %. Over all positions the two shares from the unbound structure are 59.4 % and 8.6 % (difference +50.8 points [+39.6, +61.2]).

**Sequence identity.** Only the entries, not their relatives, are absent from the training data: the targets have a median identity of 97 % to the closest training chain. Relatives do not explain the result. From the unbound structure MasifWater places 23.8 % of the bridging waters of the 11 targets below 90 % identity and 14.1 % of those of the 22 targets at or above it (from the complex, 78.7 and 78.1 %).

**Example.** The example of Fig. 4 was chosen on the two crystals alone, before any prediction for these cases was looked at: among the targets of at most 400 residues, the case with the most bridging waters that the unbound crystal also contains at positions free of neighbouring molecules and hetero groups. Without the condition on free positions the rule selects the complex of two GST-like domains (PDB 2HRK), in whose unbound crystal 12 of the 13 positions lie in a crystal contact formed by the same face of the molecule.

**Footprint.** On these targets the footprint of the partner holds slightly fewer predicted waters than random patches of the same size when the unbound structure is given (1.19 against 1.39 per 100 $Å^2$; $-0.20$ [$-0.37$, $-0.05$]), and no fewer once its curvature and hydropathy are accounted for ($+0.03$ [$-0.14$, $+0.18$]). The hydration map marks a binding site through the shape and the chemistry of the surface, not beyond them.

**Table S10: The 33 unbound–bound cases.** Target and partner as named by the benchmark; unbound, the entry of the unbound target; Res., residues of the unbound input; resolution of the complex and of the unbound crystal. Bridging waters of the complex (holo), those also present in the unbound crystal within 1.0 Å (in apo), and the number placed within 1.0 Å by MasifWater from the unbound structure (U), from the bound structure without the partner (D) and from the complex (C).

| | | | | | | Bridging waters | | Placed from | | |
|---|---|---|---|---|---|---|---|---|---|---|
| Complex | Target | Partner | Unbound | Res. | Resolution (Å) | holo | in apo | U | D | C |
| 1BVN | Tendamistat | a-amylase | 1HOE | 74 | 2.50 / 2.00 | 9 | 1 | 1 | 2 | 8 |
| 1BVN | a-amylase | Tendamistat | 1PIG | 496 | 2.50 / 2.20 | 9 | 1 | 1 | 2 | 8 |
| 1CLV | a-amylase | a-amylase inhibitor | 1JAE | 471 | 2.00 / 1.65 | 19 | 6 | 9 | 10 | 16 |
| 1DQJ | Fab Hyhel63 | HEW lysozyme | 1DQQ | 424 | 2.00 / 1.80 | 12 | 1 | 1 | 2 | 9 |
| 1FLE | Elastase | Elafin | 9EST | 240 | 1.90 / 1.90 | 7 | 1 | 0 | 0 | 5 |
| 1GPW | Amidotransferase HISH | HISF protein | 1K9V | 200 | 2.40 / 2.40 | 12 | 0 | 4 | 5 | 9 |
| 1I2M | RCC1 | Ran GTPase | 1A12 | 401 | 1.76 / 1.70 | 18 | 4 | 4 | 4 | 13 |
| 1I2M | Ran GTPase | RCC1 | 1QG4 | 202 | 1.76 / 2.50 | 18 | 0 | 0 | 6 | 13 |
| 1JIW | Alkaline metalloproteinase | Proteinase inhibitor | 1AKL | 470 | 1.74 / 2.00 | 14 | 1 | 1 | 1 | 8 |
| 1JMO | Heparin cofactor | Thrombin | 1JMJ | 397 | 2.20 / 2.35 | 7 | 0 | 0 | 0 | 3 |
| 1JTD | TEM-1 beta-lactamase | BLIP-II | 1BTL | 263 | 2.30 / 1.80 | 18 | 5 | 2 | 5 | 14 |
| 1KLU | Staphylococcus enterotoxin C3 | MHC class 2 HLA-DR1 | 1STE | 238 | 1.93 / 2.00 | 10 | 0 | 3 | 2 | 9 |
| 1KXP | Vitamin D binding protein | Actin | 1KW2 | 453 | 2.10 / 2.15 | 21 | 5 | 5 | 9 | 18 |
| 1PPE | Bovine trypsin | CMTI-1 squash inhibitor | 1BTP | 223 | 2.00 / 2.20 | 6 | 1 | 2 | 1 | 6 |
| 1RKE | Vinculin tail | Vinculin head | 3MYI | 163 | 2.35 / 2.20 | 11 | 2 | 1 | 3 | 6 |
| 1RKE | Vinculin head | Vinculin tail | 1SYQ | 259 | 2.35 / 2.42 | 11 | 0 | 0 | 2 | 6 |
| 1TMQ | RAGI inhibitor | alpha-amylase | 1B1U | 117 | 2.50 / 2.20 | 6 | 0 | 1 | 0 | 6 |
| 1TMQ | alpha-amylase | RAGI inhibitor | 1JAE | 471 | 2.50 / 1.65 | 6 | 1 | 2 | 2 | 6 |
| 1WEJ | Cytochrome C | Fab E8 | 1HRC | 104 | 1.80 / 1.90 | 9 | 1 | 1 | 1 | 5 |
| 1WEJ | Fab E8 | Cytochrome C | 1QBL | 433 | 1.80 / 2.26 | 9 | 0 | 2 | 2 | 5 |
| 2HRK | GU-4 nucleic binding protein | Glutamyl-t-RNA synthetase | 2HQT | 115 | 2.05 / 1.90 | 13 | 8 | 5 | 4 | 11 |
| 2HRK | Glutamyl-t-RNA synthetase | GU-4 nucleic binding protein | 2HRA | 180 | 2.05 / 1.90 | 13 | 4 | 3 | 5 | 11 |
| 2IDO | DNA polymerase III e exonuclease domain | HOT protein (P1 phage) | 1J54 | 174 | 2.10 / 1.70 | 7 | 3 | 2 | 3 | 7 |
| 2SIC | Streptomyces subtilisin inhibitor | Subtilisin | 3SSI | 108 | 1.80 / 2.30 | 6 | 0 | 0 | 0 | 5 |
| 2SIC | Subtilisin | Streptomyces subtilisin inhibitor | 1SUP | 275 | 1.80 / 1.60 | 6 | 1 | 0 | 2 | 5 |
| 2VXT | Murine reference antibody 125-2H FAB | Interleukin-18 | 2VXU | 430 | 1.49 / 2.36 | 19 | 3 | 2 | 2 | 17 |
| 3AAA | Actin capping protein | Myotrophin | 3AA7 | 512 | 2.20 / 1.90 | 8 | 1 | 0 | 3 | 8 |
| 3MXW | Sonic Hedgehog N-terminal domain | Anti-Shh 5E1 chimera FAB fragment | 3M1N | 164 | 1.83 / 1.85 | 17 | 5 | 2 | 2 | 11 |
| 4G6J | Interleukin-1 beta | Canakinumab antibody fragment | 4I1B | 151 | 2.03 / 2.00 | 11 | 0 | 0 | 1 | 10 |
| 4G6M | Interleukin-1 beta | Gevokizumab antibody fragment | 4I1B | 151 | 1.81 / 2.00 | 12 | 2 | 3 | 4 | 11 |
| 6DBG | Listeria monocytogenes internalin B | R303 | 1H6T | 291 | 1.51 / 1.60 | 16 | 5 | 2 | 5 | 15 |
| 7CEI | Im7 immunity protein | Colicin E7 nuclease | 1M08 | 131 | 2.30 / 2.10 | 9 | 2 | 3 | 4 | 6 |
| 7CEI | Colicin E7 nuclease | Im7 immunity protein | 1UNK | 87 | 2.30 / 1.80 | 9 | 0 | 3 | 3 | 6 |
